# SID-1, unlike its paralogs, supports import of double-stranded RNA and mutating its residues can alter its levels *in vivo*

**DOI:** 10.64898/2026.12.07.771958

**Authors:** Victoria A. Lowers, Wesley C. DeMontigny, Rowan A. Cain, Antony M. Jose

## Abstract

Entry of extracellular double-stranded RNA (dsRNA) into the cytosol to initiate RNA interference (RNAi) in the nematode *C. elegans* requires the transmembrane protein Systemic RNAi Defective (SID)-1. *In vitro* studies show SID-1 can hydrolyze lipids, which could promote movement of dsRNA across membranes. Here we evaluate the importance of SID-1 and its three paralogs for dsRNA import and the impacts of mutating SID-1 amino-acid residues. When animals lacking SID-1 paralogs singly or in combination were examined, RNAi was strongly dependent only on SID-1. Although two paralogs are upregulated in the dauer stage, we observed no SID-1-independent silencing in the intestine of dauer animals using dsRNA transported from neurons. Consistent with SID-1 being the sole member of the family required for silencing by extracellular dsRNA, the dsRNA-interacting residues in its extracellular domains are highly variable among SID-1 family proteins. Mutating residues of a functional SID-1::mCherry fusion protein revealed varied impacts on RNAi and fusion protein levels. A missense mutation that increased the confidence of SID-1:dsRNA complexes predicted by AlphaFold3 did not detectably alter RNAi efficiency or SID-1::mCherry levels. A pair of amino-acid changes expected to disrupt the SID-1:dsRNA complex eliminated all RNAi with some reduction in the levels of SID-1::mCherry. However, a mutation that disrupts the catalytic center for lipid hydrolysis eliminated all RNAi and all detectable SID-1::mCherry. Therefore, while SID-1 is central for entry of extracellular dsRNA into the cytosol, evaluating the role of lipid hydrolysis in this process requires selective disruption of its catalytic function without triggering protein loss.

## Introduction

Double-stranded RNA (dsRNA) can be imported across lipid bilayers into the cytosol by some animals. Such imported dsRNA can be used to silence genes of matching sequence through mechanisms collectively called RNA interference (RNAi) (1). In the nematode *C. elegans*, entry of extracellular dsRNA into the cytosol requires the conserved transmembrane protein **S**ystemic RNA**i D**efective (SID)-1 (2). Although SID-1 can bind dsRNA (3) and was initially proposed to be a dsRNA channel (4, 5), recent Cryo-EM structures show dsRNA binding to the extracellular domain of SID-1 in a plane that is parallel to the lipid bilayer without an obvious channel for its transit across membranes (6, 7). Thus, how the highly negatively charged dsRNA crosses the lipid bilayer to access the cytosol remains mysterious.

Three lines of evidence suggest that the SID-1-dependent import of dsRNA into the cytosol also involves endocytosis. One, factors required for efficient uptake of dsRNA include proteins that promote endocytosis such as SID-3 (8) (ACK in mammals) and its proposed interactor SID-4 (9) (NCK in mammals). Two, initial uptake into the intestine and oocytes can proceed through receptor mediated endocytosis in some cases - dsRNA from the environment can be taken up into the intestine via the receptor SID-2 (10) with subsequent cytosolic entry via SID-1 and dsRNA injected into the body cavity can be taken up into oocytes via the receptor RME-2 (11, 12) with subsequent entry in embryos via SID-1 and SID-5 (12–14). Three, functional SID-1::mCherry protein can be in intracellular punctae ((15) and this study). The mammalian homologs of SID-1, SIDT1 and SIDT2, have been implicated in the uptake of short-interfering RNA (16–18), micro RNA (19, 20), and/or dsRNA (19, 21) in cell culture or animal models. These mammalian studies also suggest a role for endocytosis (e.g. clathrin-dependent uptake in (19)) and an intracellular localization (22). However, when and where after endocytosis the transit of dsRNA into the cytosol occurs is unknown in any system.

The SID-1-dependent transport of dsRNA could require interactions with other proteins. For example, proteins along the endocytic pathway that are required for the uptake of dsRNA in other systems (e.g. clathrin and vacuolar H+-ATPase in *Drosophila* S2 cells (23)) could also play critical roles in the SID-1-dependent import of dsRNA. The cryo-EM structures of SID-1 (6, 7) and of its mammalian homologs (7, 19, 24–28) show that these proteins can form dimers. In *C. elegans*, there are three full-length paralogs of SID-1, CHUP-1, C08A9.3, and C30E1.4. These paralogs could interact with SID-1 to influence dsRNA import. Of these paralogs, **Ch**olesterol **u**ptake **p**rotein-1 (CHUP-1) is the best characterized and is required for efficient uptake of dietary cholesterol (29) but not for RNAi (30) or uptake of dsRNA into S2 cells (31).

The transport of dsRNA could involve the cotransport of other molecules or other enzymatic activities. Heterologous expression of SID-1 in S2 cells suggested that the uptake of dsRNA could be ATP-independent and can occur at 4°C (5), which is surprising for transport of large negatively charged molecules like dsRNA across a lipid bilayer. Furthermore, both short (∼50 bp) and long dsRNA (∼500 bp) are taken up using SID-1 (5). The energy for the transit of dsRNA could be supplied by the cotransport of other molecules. Intriguingly, multiple Cryo-EM structures (24–26), including a SID-1 structure (6), identify cholesterol as an associated molecule and one report suggests that SIDT1 plays a role in cholesterol uptake (32). Furthermore, overexpression of SIDT2 can alter cation transport (33). Alternatively, enzymatic modification of the lipid bilayer could reduce the barrier for dsRNA import. SID-1 belongs to a broad family of ceramide hydrolases (34) and can cleave ceramide analogs in vitro (25). Human SID-1 homologs have similarly been shown to cleave ceramide (24, 25, 27, 28) and phospholipids (19, 35). For SID-1 or any of its homologs, the extent to which co-transported molecules or hydrolyzed lipids, if any, are needed for supporting dsRNA uptake are unknown.

Here we use systematic knockouts of SID-1 and its three paralogs to establish that among these proteins, SID-1 alone is both required and sufficient for RNAi by extracellular dsRNA. By introducing missense changes into a functional SID-1::mCherry fusion protein, we discovered that some amino-acid changes that disrupt RNAi also alter the levels of fusion protein *in vivo*. This loss of protein highlights the need for disrupting dsRNA binding and/or lipid hydrolysis without impacting protein levels to study structure-function relationships and invites study of the unknown mechanisms regulating the abundance of SID-1 protein.

## Results

### SID-1 paralogs have a negligible effect on RNA interference

*C. elegans* has three full-length SID-1 paralogs: CHUP-1, C08A9.3, and C30E1.4 (Fig. 1A, see Experimental Procedures for selection criteria). The genetic screen that identified the SID-1 protein (2) isolated many alleles of *sid-1* (56 reported in (31)). Despite this large number for *sid-1*, no mutations were reported for any of the *sid-1* paralogs. Therefore, we hypothesized that any contribution of the full-length SID-1 paralogs to the uptake of dsRNA may be quantitatively minor, restricted to specific cell types, or redundant with another of its paralogs.

**Figure 1.**
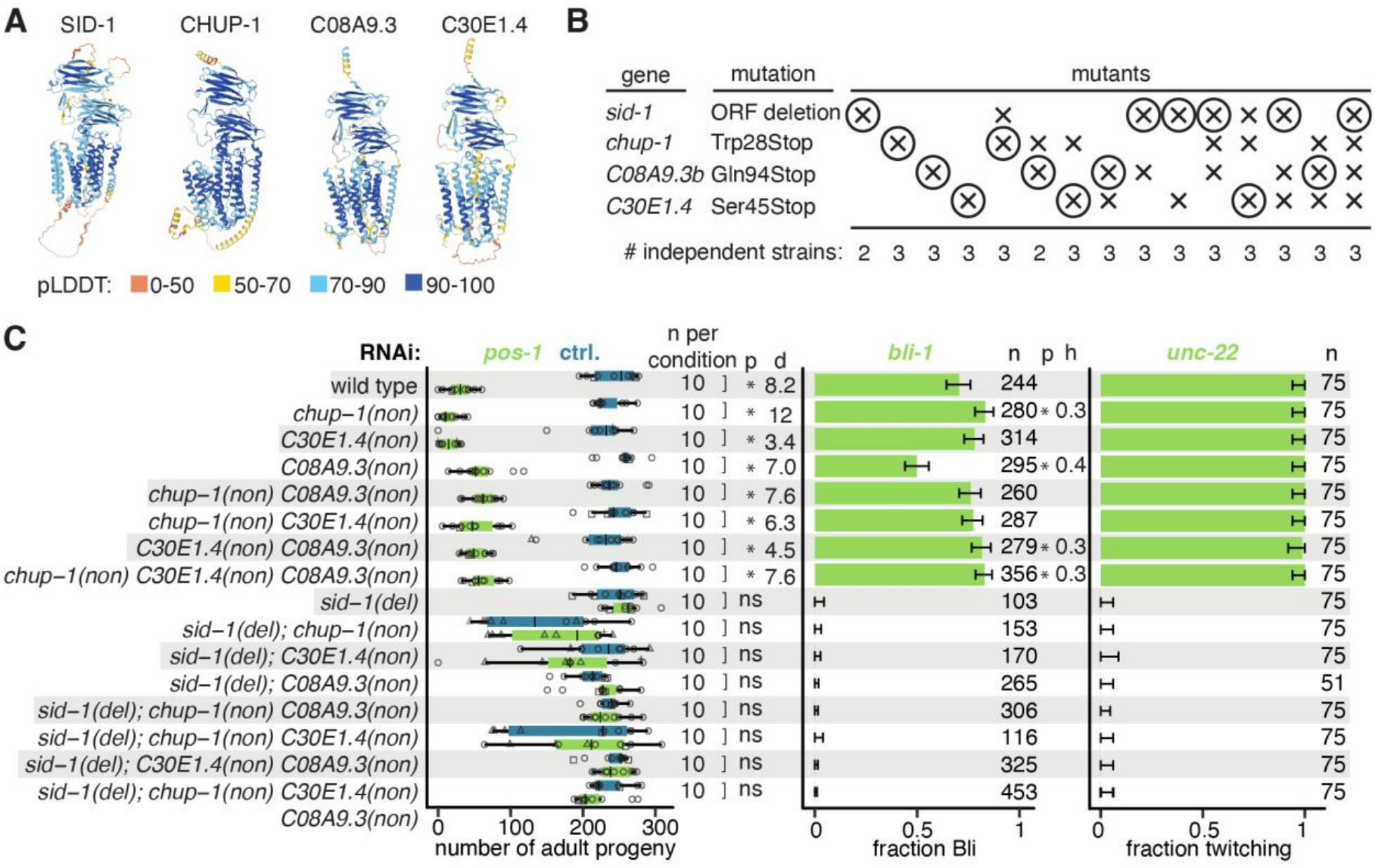
The full-length SID-1 paralogs do not have a major effect on feeding RNAi. **A**, Structures predicted by AlphaFold2 for the full-length SID-1 paralogs. Regions are colored based on pLDDT. For C08A9.3, the longer b isoform is shown. **B**, Table showing generation of single and combinatorial knockouts (x) of *sid-1* (deletion) and its full-length paralogs (premature stop codons). Circles mark the final mutation introduced to establish the numbers of independent strains as indicated. **C**, Response of animals lacking SID-1-family proteins to feeding RNAi. All single mutant and mutant combinations generated in (B) were fed bacteria with control dsRNA (ctrl, L4440), *pos-1* dsRNA, *bli-1* dsRNA or *unc-22* dsRNA, and the numbers of animals growing to adulthood (reduced upon *pos-1* silencing), or percentages showing blisters (seen upon *bli-1* silencing), or percentages twitching (seen upon *unc-22* silencing) are plotted. Left, Box plot showing progeny from parents that have a wild-type appearance (circles), developed into bag-of-worms (triangles), have protruding vulva (plus symbols), or have externalized intestine (squares). The bag-of-worms defect was most frequent in animals with a *sid-1(del)* that had been passaged for many generations, which could have resulted in genetic or epigenetic (15, 62) changes, likely contributing to the associated reduction of numbers of progeny (See Fig. S1A). Asterisks indicate significant difference for extent of silencing in strains with wild-type *sid-1* compared with that in wild type (*P*<0.05, student’s t-test with Benjamini-Hochberg corrections), n indicates number of parents per group, and Cohen’s d indicates effect sizes where relationships are significant. Middle, bar graph showing fractions of animals with blisters (fraction Bli). Error bars indicate 95% CI, asterisks indicate significant differences compared with wild type (*P*<0.05, Wilson’s estimate with continuity and Benjamini-Hochberg corrections), n indicates number of assayed animals, and Cohen’s h indicates effect sizes where relationships are significant. Right, Bar graph showing fractions of animals that twitch (fraction twitching). Errors bars, asterisks, n, and h are as in middle. Also see Fig. S1B for re-examination of weak defects.

A possible role for some SID-1 paralogs in the import of dsRNA into cells was noted using knockdown experiments (36). To comprehensively evaluate the roles of SID-1 paralogs in gene silencing, we generated 15 single or multiple mutant combinations using genome editing. Specifically, we introduced premature stop codons in genes encoding CHUP-1, C08A9.3, or C30E1.4 to generate single mutants, followed by successive mutation of additional paralogs, including *sid-1*, to generate mutant combinations (Fig. 1B). Response to feeding RNAi was evaluated for all mutants by targeting three genes, which when silenced result in easily scorable defects: germline gene *pos-1,* resulting in embryonic lethality, hypodermal gene *bli-1,* resulting in fluid-filled distention of the cuticle, and muscle gene *unc-22,* resulting in twitching in the paralytic levamisole. In all cases, no reproducible defect was detectable in any strains that had wild-type SID-1 (Fig. 1, Fig. S1).

Modest effects detectable in some assays were not reliable. Some variability in the brood sizes of strains with a *sid-1* deletion regardless of added dsRNA (Fig. 1C *left*) appeared correlated with the *sid-1* deletion used (Fig. S1A) and therefore not attributable to mutations in *sid-1* paralogs. The modest and variable effects detected in C08A9.3 are intriguing because prior work by other groups (see next section) has suggested a role for this paralog in RNAi. However, the change in the effect size of *pos-1* silencing (Fig. 1C *left,* Cohen’s *d* of 8.2 in wild type vs. 7.0 in animals lacking C08A9.3) also varied upon repeating the assay (Fig. S1B; Cohen’s *d* of 4.7 in wild-type animals vs 2.7-8.9 in animals lacking C08A9.3). In addition, minor differences in *bli-1* (Fig. 1C *middle*, Cohen’s *h < 0.5*) silencing efficiency observed in the absence of C08A9.3 were not reproducible when repeated with three independent isolates (Fig. S1B).

In summary, there is no robustly detectable role of SID-1 paralogs in RNAi when tested using animals grown under laboratory conditions.

### C08A9.3[C650Y] alone does not detectably enhance RNAi in neurons

Genes expressed in *C. elegans* neurons are not efficiently silenced (37, 38). This inefficiency can be improved by overexpression of SID-1 in neurons (39), which improves import of dsRNA, mutation of retinoblastoma tumor suppressor pathway genes such as *lin-15B* (40), which results in misexpression of silencing factors, or mutation of regulators of endogenous small RNA production such as *eri-1* (41) or *rrf-3* (42), which enhances silencing by exogenously added dsRNA (Fig 2A). A strain that shows enhanced neuronal RNAi obtained from the screen included a mutation in *lin-15B*, *hd126*, which alters splicing (43) and a linked unidentified mutation. This linked secondary mutation, designated *nre-1(hd20),* was inferred to enhance the effects of *lin-15B(hd126)* by comparing the strain from the screen with *lin-15B* null mutants (43). Mapping of *nre-1* placed it close to *lin-15B* and a mutation in C08A9.3, predicted to encode C08A9.3[C650Y], made this SID-1 paralog the strongest candidate for *nre-1* (44) (Fig. 2B). While our assays for RNAi in the embryo (*pos-1*), hypodermis (*bli-1*), and body-wall muscles (*unc-22*) did not reveal a strong role for C08A9.3 in RNAi, these reports invite an examination of the specific C650Y change in C08A9.3

**Figure 2.**
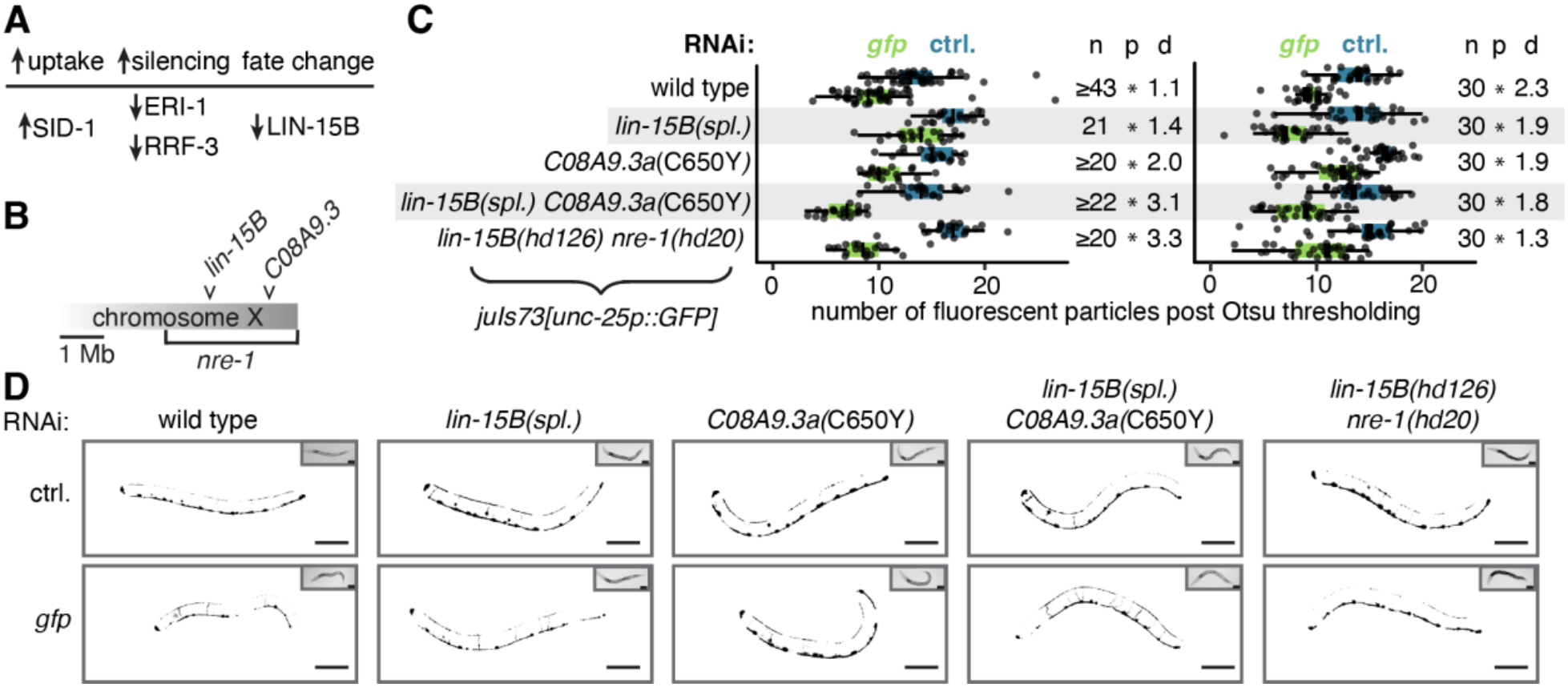
C08A9.3(C650Y) is likely not responsible for the enhanced neuronal RNAi observed in putative *nre-1*(-) *lin-15B(-)* double mutants. **A,** Table showing strategies to increase efficiency of RNAi targeting neuronal genes by increasing (SID-1) or decreasing (ERI-1, RRF-3, LIN-15B) levels of regulators. **B,** Schematic of the X chromosome end with known locations of *lin-15B* and *C08A9.3* and mapped location of *nre-1* (43). **C,** Box plots showing counts of neuronal cell bodies in replicate experiments identified using Otsu thresholding. Animals with *juIs73[unc-25p::gfp]* or in addition with a missense variant in C08A9.3a (C650Y), an *hd126*-like splice acceptor mutation in *lin-15B* (*spl.*), both mutations, or *lin-15B* (*spl.*) and *nre-1(hd20)* were fed bacteria expressing control dsRNA (ctrl, L4440) or *gfp*-dsRNA (*gfp*). Asterisks, error bars, n (per condition), and d are as in Fig. 1C, left. **D,** Pairs of representative images of L4-staged animals showing GFP fluorescence from *unc-25p::gfp* in neurons after feeding RNAi. Insets show DIC images.

To directly test if the C08A9.3[C650Y] missense variant could enhance RNAi within neurons, we used genome editing to generate animals that have C08A9.3[C650Y], *lin-15B(ZK662.4.1:c.2769-1G>A),* which mimics *lin-15B(hd126),* or both and compared silencing in neurons with that of an outcrossed version of the strain isolated from the genetic screen (*nre-1(hd20) lin-15B(hd126)*). Neuronal silencing in response to *gfp*-dsRNA was measured using a neuronally expressed transgene (*unc-25p::GFP)*. While silencing was detectable in all strains (Fig. 2C and 2D), the effect sizes varied between repeats such that no strain showed a reproducible enhancement of silencing when compared with a wild-type background. As multi-copy transgenes like the one driving neuronally expressed GFP can limit gene silencing (45), more sensitive assays could better discriminate between these strains. Therefore, we conclude provisionally that C08A9.3[C650Y] alone does not detectably enhance neuronal RNAi.

### Upregulation of two SID-1 paralogs in dauer animals does not enable RNAi in *sid-1*(-) animals

*C. elegans* has adapted to survive for long periods without food by staying in an alternative third larval stage called dauer where its mouth is sealed along with other physiological adaptations (46). Because of these changes, RNAi by the import of dsRNA into cells cannot be readily tested using injection of dsRNA or ingestion of bacterial dsRNA. Intriguingly, the relative mRNA levels of the two SID-1 paralogs, C08A9.3 and C30E1.4, increase in dauer animals (Fig. 3A and 3B) (47), raising the possibility that these paralogs have a role in the dauer stage. To test if these paralogs could compensate for a lack of SID-1 in dauer animals, we examined *gfp* silencing within the dauer intestine of *sur-5::gfp* and *sur-5::gfp; sid-1*(-) animals in response to *gfp*-dsRNA from neurons (48) (Fig. 3C). Silencing was strictly SID-1-dependent (Fig. 3D and 3E). While no role is detectable in RNAi for these paralogs, the increased expression in dauer could indicate other stage-specific role(s).

**Figure 3.**
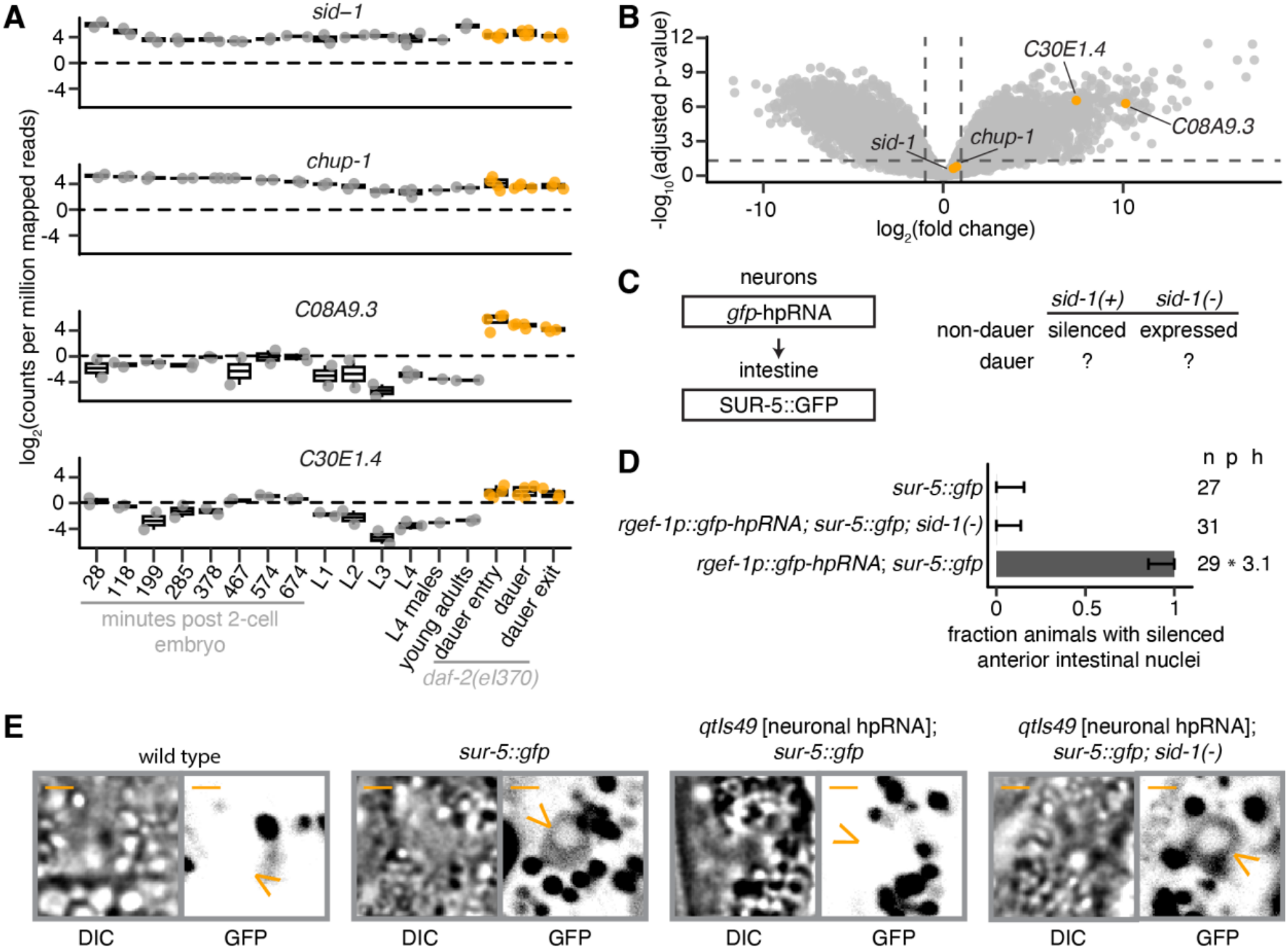
Two paralogs of SID-1 are upregulated in dauer animals, but do not enable silencing by neuronal dsRNA in *sid-1(-)* dauers. **A**, Box plot showing stage-specific gene expression of *C. elegans* SID-1 paralogs as reported in (63–66), summarized using The Caenorhabditis RNA-seq Browser (67). Dauer-related RNA-seq datasets are highlighted in orange. **B**, Volcano plot showing relative levels of mRNAs encoding full-length SID-1 family proteins (orange) in L3-staged N2 and dauer-staged *daf-2(e1370)* animals generated using data from sources cited in (A). Adjusted p-values were obtained using Benjamini-Hochberg correction. Vertical dotted lines indicate log_2_(fold change) = +/-1, while the horizontal dotted line indicates p = 0.05. **C**, Assay for silencing by extracellular dsRNA in dauer animals. *Left*, Schematic illustrating transport of dsRNA from neurons expressing *gfp* hairpin RNA (*gfp*-hpRNA) causing silencing of nuclear-localized SUR-5::GFP in the intestine. *Right*, Expected outcomes in wild-type animals and unknown outcomes in dauer animals with or without SID-1. **D,** Bar graph showing percentages of dauer animals that show silencing of *sur-5::GFP* in anterior intestinal nuclei by neuronal dsRNA (*prgef-1::gfp-hpRNA*) in animals with or without SID-1. Dauer animals expressing SUR-5::GFP without any dsRNA were compared as controls. Asterisks, error bars, n, and h are as in Fig. 1C, right. **E**, Representative images of an anterior intestinal nucleus (arrowhead) from each group in Fig. 3D. Scale bars, 2 µm.

### Patterns of sequence conservation in SID-1 family proteins support divergent functions

Phylogenetic analyses suggest that SID-1 belongs to an ancient multigene family that predates the divergence of animals from fungi (Fig. 4; (49)). Outside of animal lineages, homologs can be found in both amoebozoans (50) and choanoflagellates (21) (outgroup in Fig. 4A, left) but are absent in fungi. They appear to be present in many metazoan classes (49 classes of 98 total in RefSeq’s non-redundant database (51)). Although limited genomic data for some classes precludes the inference of SID-1 loss, notable classes that lack SID-1 despite genomic data with >100,000 protein entries in NCBI include *Clitellata* (segmented worms and leeches), tunicates, and ostracods. Other groups that also appear to lack this gene include *Brachycera*, a suborder of flies that includes *Drosophila melanogaster*, and *Acari*, a subclass of mites and ticks that includes *Ixodes*. While losses are difficult to establish with certainty, this pattern of losses supports the idea that, if universally present, the import of dsRNA into cells likely does not rely on a SID-1 family protein in every case.

**Figure 4.**
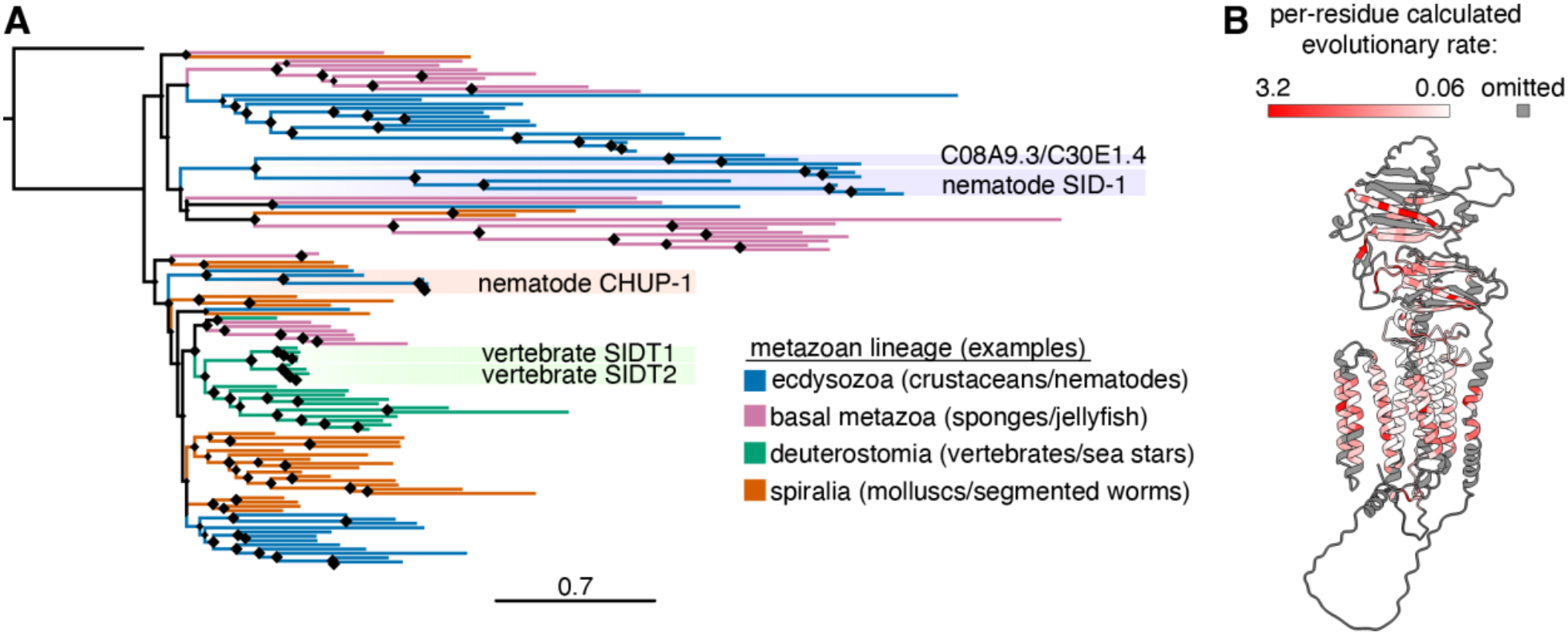
SID-1, a member of an ancient gene family, may have undergone diversifying selection. **A,** Bootstrap consensus phylogeny of SID-1 and homologous proteins across Metazoa. The tree is rooted with the sequence from the choanoflagellate *Salpingoeca rosetta*. Black diamonds at internal nodes indicate bootstrap score (0-100). Scale bar, 0.7 substitutions per site. **B**, AlphaFold2 predicted structure of SID-1 indicating locations of inferred fast-evolving residues. The evolutionary rate of each residue, determined by IQTREE2’s empirical Bayesian rate estimator, is painted on the AlphaFold2-predicted structure of SID-1 (fast, red; slow, white). Sites omitted from the final trimmed alignment are in grey.

A phylogenetic tree considering all full length (≥600 residue) SID-1 family proteins and including representatives from all metazoan phyla (52), identifies C08A9.3 and C30E1.4 as clustering closer to SID-1 than CHUP-1 (Fig. 4A, left). Despite their broad conservation across Metazoa, SID-1 homologs exhibit substantial sequence diversity, as reflected by the long branch lengths. The branch lengths representing nematode SID-1, C08A9.3, and C30E1.4 are longer than those representing mammalian SIDT1/SIDT2 and nematode CHUP-1 lineages (Fig. 4A, left), suggesting that SID-1 and its orthologs have substantially greater sequence heterogeneity than CHUP-1 and its orthologs. Consistently, when orthologs from three other nematodes *C. briggsae*, *C. remanei*, and *C. brenneri* are compared, SID-1 orthologs have ∼60-71% identity (Fig. S2 and S3) and CHUP-1 orthologs have 91-92% identity (Fig. S2). As a reference, ∼70% of 1:1 orthologs in *C. elegans* and *C. briggsae* are 60-90% identical (53, 54). Despite the greater variation among SID-1 orthologs compared to CHUP-1 orthologs, SID-1 proteins in these species can support dsRNA import (10, 31, 55).

A recently solved cryo-EM structure shows that SID-1 forms homodimers where each subunit interacts with dsRNA (8XC1 (6) in PDB). The monomeric structures for CHUP-1, C08A9.3 and C30E1.4 predicted by AlphaFold2 align well with a single SID-1 protein from the dimeric cryo-EM structure (Table S1, TM-scores). Consistently, homodimers with extensive interaction surfaces are predicted by AlphaFold3 for all three SID-1 paralogs (Table S2). In contrast, heterodimers of SID-1 with its paralogs are not predicted to have extensive interaction surfaces (Table S2). Only the SID-1 extracellular domain (ECD), which resembles the jelly-roll domain (56) of the nematode-infecting Orsay virus (57, 58) (S in Fig. S4), is predicted to have a high-confidence interaction surface with 50-bp dsRNA (∼78 atom-pairs with maxPAE < 5 Å and distance < 6 Å), but such an interaction was not detected when using hpRNA with 50 paired bases (Table S1). Similar examination of the mammalian homologs of SID-1 (2), SIDT1 (16) and SIDT2 (59), predicted heterodimerization (Table S2) but did not predict interactions with dsRNA, consistent with less positively charged extracellular domains in these proteins (Table S1).

Mapping the inferred per-residue evolutionary rate, when available, for each SID-1 residue onto its AlphaFold2 predicted structure reveals many rapidly evolving residues in the ECD (Fig. 4B and S5) with 4 residues (H166, H169, D171, and K301) that overlap with the 25 residues implicated in the SID-1:dsRNA interaction (6) (Fig. S3; p=0.012 by hypergeometric test for overlap). A positively charged loop (132–144) experimentally shown to aid dsRNA binding by purified SID-1 (binding reduced by ∼2-fold in a triple Alanine mutant in (7)) is similarly positively charged in nematode SID-1 homologs but not in the SID-1 paralogs (Fig. S3; Fig. S6). Consistent with only SID-1 interacting with dsRNA, the SID-1 ECD has more positive charge than the paralogs (16% vs <13% in paralogs, Table S1), most ECD residues implicated in the SID-1:dsRNA interaction by the reference cryo-EM structure (6) (black circles in Fig. S6) are not conserved in SID-1 paralogs (Fig. S6), and AlphaFold3 does not predict confident interactions between the SID-1 paralogs and dsRNA (Table S1). Thus, sequence divergence likely contributes to the lack of detectable dsRNA transport function for the SID-1 paralogs *in vivo*.

### A specific SID-1::mCherry fusion protein supports RNAi

A functional SID-1 fusion protein that can be easily visualized in live animals is a useful tool for evaluating the roles of domains and residues of SID-1 in the import of dsRNA and subsequent silencing. Prior work generated a SID-1::mCherry fusion with an N-terminal linker (GGGGSGGGGSGGGGS) and a C-terminal linker (GSGSG) that showed localization in intracellular punctae and retained some function, enabling *unc-22* RNAi but not *bli-1* RNAi (15). In this partially functional fusion protein, mCherry along with the linkers is inserted after Ala399 within an intracellular loop (Fig. 5A). Surprisingly, animals with mCherry inserted at the same position but without the N-terminal linker preserved SID-1::mCherry expression (Fig. 5B) and more RNAi function (Fig. 5C). Both *unc-22* silencing and *bli-1* silencing were comparable to wild-type in some cases (Fig. 5C). Comparing additional *bli-1* RNAi experiments where wild-type silencing varied (from ∼97% to ∼39% silencing) revealed a modest reduction in *bli-1* silencing in animals with this most functional SID-1::mCherry (Fig. S7; Cohen’s *d* of ∼1). Similarly tagging at Arg364 preserved expression (Fig. 5A and 5B) but did not improve function (Fig. 5C). Therefore, the SID-1::mCherry fusion after A399 without an N-terminal linker (SID-1::mCherry hereafter), retains substantial function as assessed by multiple assays, making it a useful tool for evaluating the impact of changes in SID-1.

**Figure 5.**
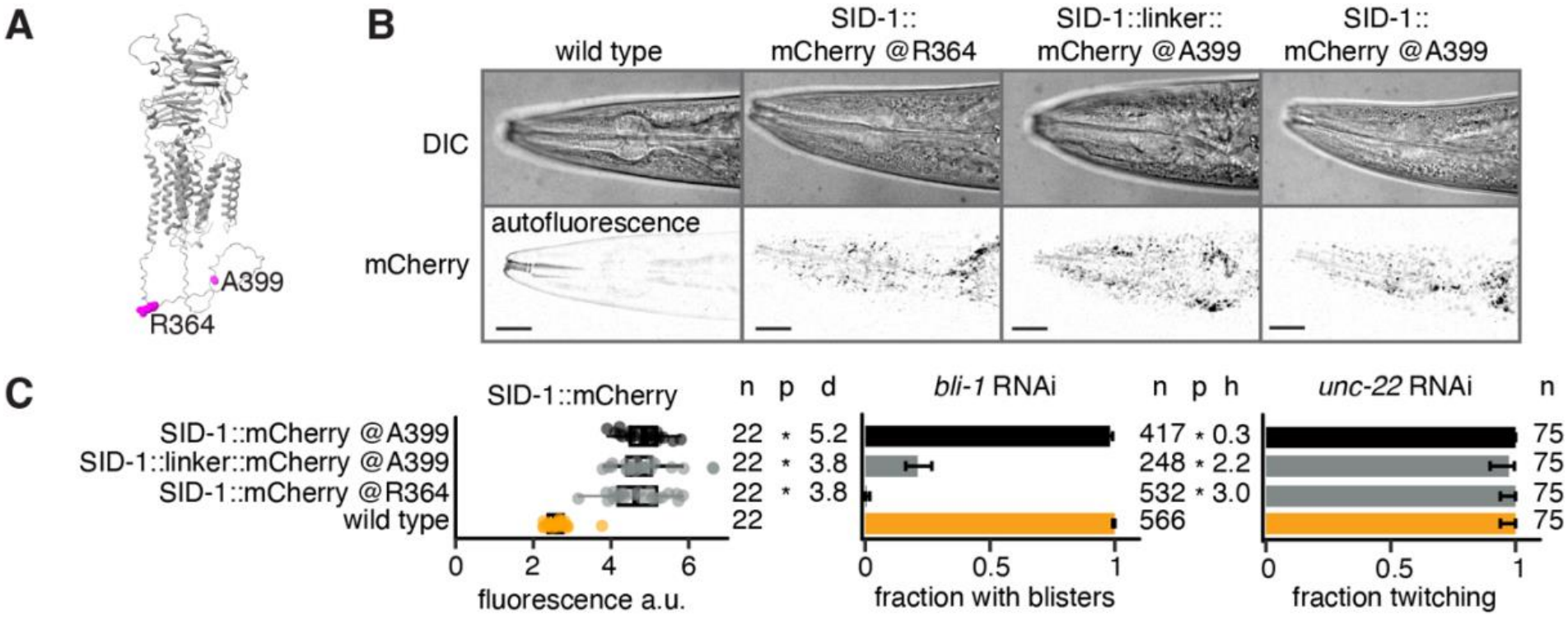
A specific SID-1::mCherry fusion protein enables efficient RNAi. **A,** Structure of SID-1 as predicted by AlphaFold2 showing residues (magenta) after which the mCherry protein is expected to be fused within the large intracellular loop in different animals with endogenous tagging of *sid-1* with *mCherryΔpi* sequences. **B,** Representative DIC (single plane) and mCherry fluorescence (sum of Z stack) images of the head region of young adult animals without any tags (wild type), and with mCherry tags following specific residues of SID-1 (inserted after R364 or after A399) with or without an added 5’ linker. Scale bars, 20µm. **C,** *Left*, Box plot showing fluorescence in the head region from young adult animals of strains represented in (B). *Middle*, Response of strains in *left* to *bli-1* RNAi. *Right*, Response of strains in left to *unc-22* RNAi. Asterisks indicate significant differences with respect to wild type, and d, h, and n are as in Fig. 1C.

### Missense variants in SID-1 can eliminate all RNAi or additionally eliminate all protein

The recent structures of SID-1 revealed that bound dsRNA is positioned parallel to the plane of the membrane with no obvious channels for crossing the membrane (6, 7). Intriguingly, multiple groups also reported lipid hydrolysis activity for SID-1 (25) and its homologs (7, 19, 24, 25, 28, 35) catalyzed by an active site within the transmembrane domains with a coordinated divalent cation (likely Zn^2+^). An exciting possibility suggested by these observations is that remodeling of local membrane by the lipid hydrolysis facilitates traversal of the membrane by dsRNA. Tests of such hypotheses require selective perturbation of the binding of dsRNA and lipid hydrolysis while preserving protein expression and localization, which could be obtained in principle by selectively mutating critical residues in SID-1.

The SID-1:dsRNA interaction captured by the 2.1 Å cryo-EM structure 8XC1 (6) reveals key residues of SID-1 engaged in hydrogen bonding (Q65, D171, Q174, Q192, and N297) or electrostatic interactions (K43, K45, K73, H134, R135, K136, R137, H138, R139, R164, H166, H169, R172, K179, K181, K187, K193, K198, K299, and K301) with dsRNA. Loop 132-144, which contains some of these residues, cannot be resolved in the absence of dsRNA (6, 7), and differs in resolution and position between 8XC1 and another 3.7 Å cryo-EM structure of SID-1:dsRNA (7) (Fig. 6A; 8XC1 vs. 8HKE rmsd = 3.6 Å). Incidentally, AlphaFold3 predictions of dsRNA interactions with just the extracellular domain of SID-1 without added Mg^2+^ ions also do not constrain this loop (Fig. 6D, *left*). We tested SID-1 variants with substitutions that increase side chain pKa in most cases (since residues with high pKa are common interactors with dsRNA (60)) for interaction with dsRNA *in silico* using AlphaFold3 (Fig. 6B). Of the 152 tested variants with one, two and three residue changes, all four variants that increased the confidence of predicted interactions with dsRNA included a Q65N change (Fig. 6C). Notably, predictions with this increase in SID-1:dsRNA interaction did not include any new interactions by residues within the loop that differs between 8XC1 and 8XHE (Fig. 6D). Introduction of the Q65N change into animals with the most functional SID-1::mCherry using genome editing did not impact protein abundance (Fig. 6E, left) or RNAi (Fig. 6E, right). Thus, a missense change (Q65N) that increases the confidence of AlphaFold3-predicted SID-1:dsRNA complexes did not detectably alter SID-1 abundance or function *in vivo*.

**Figure 6.**
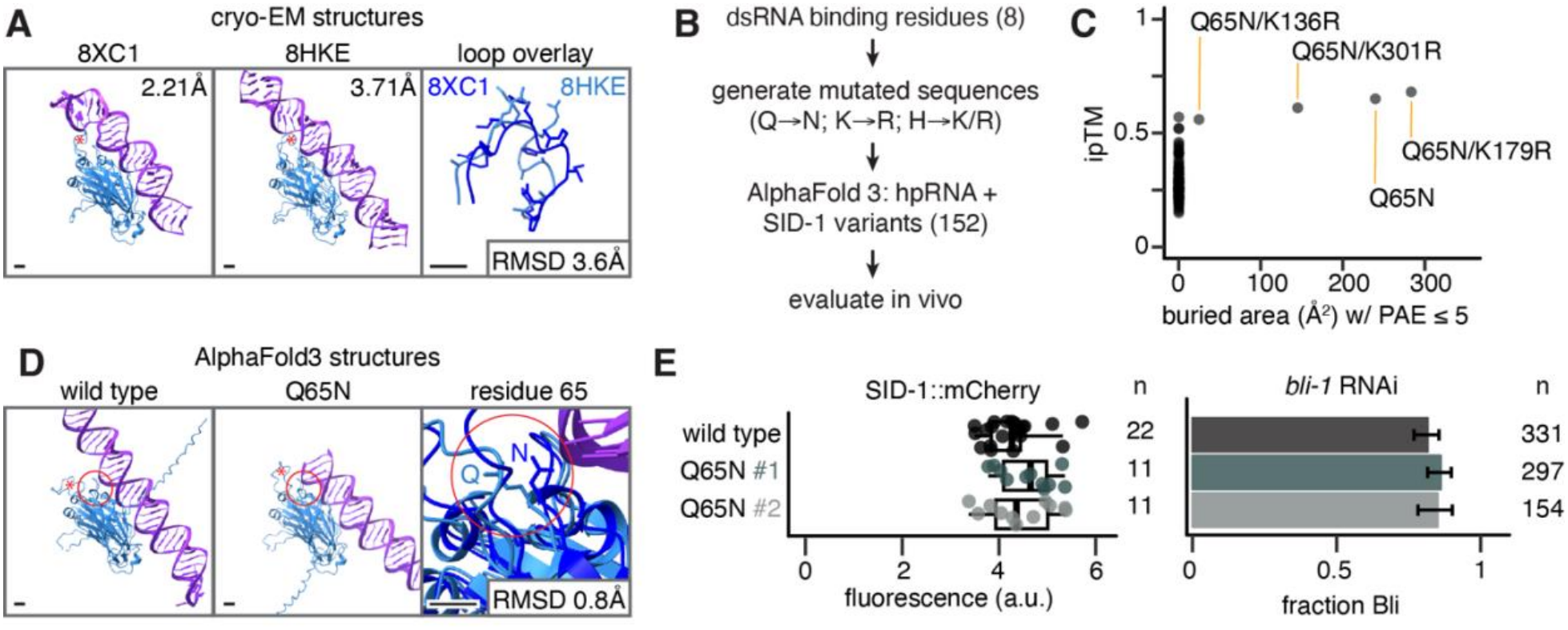
Structure-inspired mutation that increases the AlphaFold confidence in SID-1:dsRNA complexes does not detectably alter function. **A,** Structure of the extracellular region of SID-1 (blue) with dsRNA (purple) as determined by cryo-EM (*left* and *center). Left*: a loop with differences between the two cryo-EM structures (8XC1 and 8HKE with RMSD = 3.6Å for the Cα atoms of the loop only) that is not predicted as interacting with dsRNA by AlphaFold is highlighted with an asterisk. scale bars, 5Å. **B,** Workflow for an Alphafold3-based screen for interaction between 152 SID-1 extracellular domain variants, with one to three of the indicated amino acid changes (at Q65, H134, K136, H138, Q174, Q192, K299, and K301), and hpRNA. **C,** Scatter plot showing ipTM and buried area between SID-1 variants and dsRNA with predicted aligned error (PAE) ≤5Å. Variants without significant buried area at PAE ≤5Å cluster at zero, including wild-type SID-1. **D,** Alphafold3-predicted structures of the extracellular regions of SID-1 with dsRNA, colors and asterisks as in **(A).** Residue Q65 or N65, which resulted from the AlphaFold screen, is highlighted by a circle. Pruned RMSD (255 of 321 atom pairs with the loop trimmed) between the extracellular domain predictions is indicated. **E,** *Left*, Boxplot showing quantification of fluorescence from SID-1::mCherry in otherwise wild-type animals or from two strains (#1 and #2) with SID-1(Q65N)::mCherry. Quantification was performed as in Fig. 5C *left.* Sample sizes and statistical comparisons with wild-type SID-1::mCherry are as in Fig. 1C *left*. *Right:* Bar plot showing rates of *bli-1* silencing in strains as in *left*. Sample sizes and statistical comparisons with wild-type SID-1::mCherry are as in Fig. 1C *middle*.

Mutations isolated in the genetic screen that identified *sid-1* (2), include those that cause changes in putative dsRNA-binding residues (e.g., R172W) and in Zn^2+^ coordinating residues (e.g., S536I) that have been subsequently reanalyzed to verify their importance for RNAi (2, 31). Therefore, we used genome editing to generate SID-1::mCherry worms with R172W and A173T, two changes identified by the screen and expected to disrupt dsRNA binding, and animals with S536I, which could disrupt lipid hydrolysis and had been inferred to cause a dominant negative effect in heterologous systems (4) (Fig. 7A). While both mutants eliminated all detectable RNAi as expected (Fig. 7B), only animals with SID-1[R172W,A173T]::mCherry had detectable protein (Fig. 7C) as quantified using mCherry fluorescence (Fig. 7D). This unexpected impact on protein levels - a reduction in SID-1[R172W,A173T] and complete loss of SID-1[S536I] - is associated with detectable mRNA (Fig. S8). Thus, there is a mechanism of regulated protein turnover acting on SID-1 either in response to loss of specific functions or altered protein folding. Therefore, although S536I alters a key residue that is part of a conserved H3SD acid ceramidase motif (34) (S536, H540, D551, H740, H744 in SID-1), we cannot infer anything about the role of lipid hydrolysis in RNAi using this mutant because of complete loss of SID-1[S536I]::mCherry protein.

**Figure 7.**
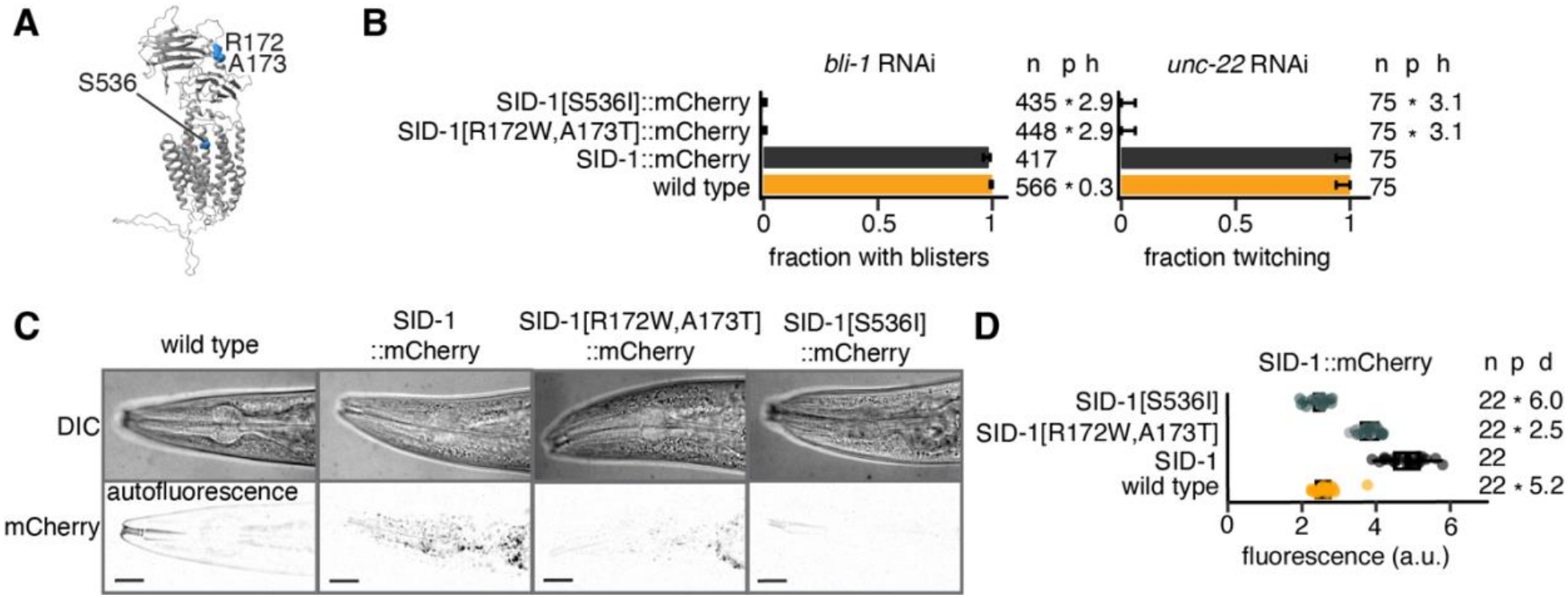
Some missense variants of SID-1 result in protein loss. **A,** Structure of SID-1 as predicted by AlphaFold2 showing residues targeted for missense mutations (blue). **B, *Left:*** response of strains to *bli-1* RNAi. *Right*: Response of strains to *unc-22* RNAi. Asterisks indicate significant differences with respect to SID-1::mCherry, and d, h, and n are as in Fig. 1C. **C,** DIC (single plane) and mCherry fluorescence (sum of Z stack) images of the head region of young adult animals without any tags (wild type), or with SID-1::mCherry either alone or in combination with the indicated missense variant of SID-1. **D,** Box plot showing fluorescence in the head region from young adult animals of strains represented in (C). Two strains were imaged for each missense variant (light and dark grey). *Middle*, Wild-type and SID-1::mCherry control images, fluorescent quantification, and gene silencing quantifications shown in Fig. 5 are shown here.

Together, these results reveal that SID-1 protein levels can vary when missense mutations are introduced (complete loss in SID-1[S536I], reduction in SID-1[R172W,A173T], and no change in SID-1[Q65N]) and that evaluating expression *in vivo* using SID-1::mCherry fluorescence is useful for stratifying missense changes by their impact on protein levels.

## Discussion

Our results suggest that (a) the SID-1 paralogs do not contribute to the import of dsRNA into cells, consistent with their sequence divergence, (b) a functional SID-1::mCherry fusion protein that supports RNAi can enable evaluation of key residues *in vivo*, and (c) some amino acid substitutions in SID-1 can drastically reduce protein levels, revealing regulation of abundance in response to changes in structure or function.

### Functions of the SID-1 family proteins in *C. elegans*

No roles in the import of dsRNA were detectable for the three SID-1 paralogs when tested using dsRNA imported through the intestine (Fig. 1, Fig. 2, Fig. S1) or from neurons (Fig. 3). These results are consistent with the sequence changes in the dsRNA-binding regions when SID-1 is compared with its paralogs (Fig. S6). However, roles for these paralogs in dsRNA import in different genetic backgrounds, under different physiological conditions, or in untested cell types cannot be excluded. The striking conservation of CHUP-1 among nematodes (91-92%, compared with the 48-71% for other paralogs; Fig. S2) and its demonstrated roles in the uptake of cholesterol (29) argue strongly for a different selected function for this protein. Nevertheless, the full complement of substrates for SID-1 or any of its paralogs remains unknown. The search for the *in vivo* function(s) for each of these proteins could be informed by their expression patterns. For example, the abundance and subcellular localization of SID-1 changes dramatically across development, with animal-wide enrichment during the first larval stage (15). The levels of two paralogs are increased in dauer animals, an alternative third larval stage, generated by mutating *daf-2* (∼1,130-fold for C08A9.3 and ∼170-fold for C30E1.4 in Fig. 3; (47)). This upregulation is intriguing given cholesterol uptake by CHUP-1 (29) and human SIDT1 and SIDT2 (32) because cholesterol is the precursor for hormones driving dauer development (reviewed in (61)). The knockout combinations generated here (Fig. 1) can be used to look for defects in other processes to establish the selected functions(s) of SID-1 and each paralog, if any.

### Dissecting the function(s) of SID-1

How SID-1 facilitates dsRNA transport across membranes remains unknown. Local lipid hydrolysis by SID-1 could destabilize the lipid bilayer sufficiently to enable dsRNA bound with its long axis along the plane of the membrane to transit the bilayer (Fig. S9). This speculative model incorporates findings from three approaches in the field: (1) in vitro studies demonstrating that SID-1 can act as a ceramidase (25) and bind a wide range of dsRNA lengths (3); (2) studies in heterologous *Drosophila* S2 cells that suggest minimal dependence on ATP for SID-1-dependent dsRNA entry (5) and that dsRNA of varying lengths can be taken up (4, 5); (3) *in vivo C. elegans* studies suggest that dsRNA of different lengths can enter cells and cause gene silencing (5, 15). This model predicts that long dsRNA will induce clustering of SID-1 and that selectively blocking ceramidase activity will prevent dsRNA transport despite dsRNA binding.

To critically evaluate this model and others that could be envisioned, we need to perturb aspects of SID-1 structure and evaluate the transit of dsRNA across lipid bilayers. While in principle, reconstitution of SID-1 alone in bilayers or expression of SID-1 in heterologous systems like *Drosophila* S2 cells (5) could faithfully recapitulate the mechanism of dsRNA import, the *in vivo* context where dsRNA enters cells remains poorly defined. When tagging SID-1 with mCherry (15) and introducing missense mutations into SID-1 (Fig. 5 and Fig. 7), we discovered that some perturbations of structure can drastically reduce SID-1::mCherry protein levels. Such regulatory mechanisms may not be preserved in heterologous systems, underscoring the importance of *in vivo* structure-function analysis using native proteins. For example, the S536I variant of SID-1 has been inferred to have dominant negative effects when expressed in S2 cells (4) and could impair the ceramidase activity of SID-1 because of its proximity to the Zn^2+^ ion at the active site (6, 7). However, introducing this change into a functional SID-1::mCherry in *C. elegans* animals eliminated all detectable protein (Fig. 7), precluding any inference on the specific importance of the ceramidase activity of SID-1 for the import of dsRNA into the cytosol. Thus, the SID-1::mCherry endogenous tag (Fig. 5) is useful for visualizing natively expressed protein variants before evaluating them for dsRNA import using gene silencing of sensitive targets like *bli-1* (45) and/or extracellular delivery of fluorescent dsRNA (11).

## Experimental Procedures

### Strains

*C. elegans* strains were cultured at 20°C on Nematode Growth Media (NGM) plates seeded with *E. coli* OP50. Some strains used in this study were obtained from the Caenorhabditis Genetics Center (CGC), generated in previous studies, or generated here using genome editing and/or genetic crosses.

#### Strains generated prior to this study

Generation of AMJ1438 (*sid-1(jam172)* V or SID-1::mCherry after A399), AMJ1483 (*sid-1(jam193)* V or SID-1::linker::mCherry after A399), a sibling isolate to AMJ1485), and AMJ1324 (*sid-1(jam113[del])* V) was previously reported (15). Generation of AMJ975 (*sur-5(jam79[sur-5::gfp])* IV), AMJ976 (*qtIs49* III*; sur-5(jam79[sur-5::gfp])* IV), AMJ8 (*juIs73[unc-25p::gfp]* III, outcrossed from CZ1197 (68), and AMJ978 (*qtIs49 III; sur-5(jam79[sur-5::gfp])* IV*; sid-1(qt9)* V) were reported in (48, 69). Generation of VH624 (*rhIs13* V; *nre-1(hd20) lin-15B(hd126)* X) was reported in (43) and obtained from the CGC.

#### Genome editing

##### To generate missense, nonsense, or deletion mutants

The following general protocol was followed for generating mutants unless specified below. To generate each edit, 0.56µg crRNA from a 10µM stock in TE buffer was mixed with 1.9µg tracrRNA (IDT, cat no. 1073189) from a 0.77µg/µL stock in duplex buffer. An annealing step was performed in most cases by heating the mixture to 95°C for 1-5 minutes and cooling to room temperature. The cooled RNA was mixed with 1µg Cas9 (PNA Bio CP01) from a 1µg/µL stock in 20% glycerol and incubated at 37°C for 10-15 min, then combined with ≥2µg of the respective homology repair template (HRT) in the form of a single-stranded oligonucleotide resuspended to 100µM in nuclease-free water. 0.4-1.2µg pRF4 plasmid carrying *rol-6(su1006)* was added as a co-injection marker with nuclease free-water up to 10µL, then centrifuged for 30 minutes at 14,000 rpm. The gonads of young adult animal (>24 hr post L4) were injected as previously described (70, 71). Animals were isolated and genotyped to identify edits using duplex PCR and restriction enzyme (NEB) digestion for missense and nonsense alleles or using triplex PCR for deletions and then edits were homozygosed. Sanger sequencing (Azenta or Psomagen) was used to verify the reported changes. See Table S3, S4, and S5 for relevant oligonucleotides and sequences.

##### To generate SID-1 with mCherry inserted after R364

Genomic insertions of *mCherryΔpi* sequences were generated as above using homology repair templates amplified using Q5 polymerase (NEB M0491S) and primers with 30bp overlap with the desired insertion site from the pSD6 plasmid, which carries an mCherry variant mutated to reduce piRNA-binding (as per (72)). Triplex PCR was used to identify the presence of desired insertions and to homozygose the insertion. Sanger sequencing (Psomagen) was used to sequence the tag and surrounding sequences corresponding to the homology repair template. One of the verified isolates was designated as AMJ1850.

##### To introduce S536I into wild-type animals

AMJ1402 [*sid-1(jam160)* V was generated following methods described in (15). Briefly, crRNA and tracrRNA were incubated with Cas9 for 10 minutes at 37°C, then combined with pRF4 plasmid and an HRT containing a *C04F5.1.1*:c.1607G>T mutation which mimics the *qt2* allele for a S536I change, with the inclusion of an additional silent c.1611C>G mutation to disrupt the protospacer adjacent motif which was targeted for the genome edit. The gonads of young adult animals were injected. Animals of the following generation were isolated and genotyped to identify edits using duplex PCR and BfaI (NEB) digestion, then edits were homozygosed. Sanger sequencing was used to verify the expected changes.

##### To generate SID-1[S536I] with mCherry inserted after A399

To introduce the S536I change into SID-1::mCherry at A399, the surrounding genomic DNA (∼575 bp) was amplified from AMJ1402 using Q5 polymerase (NEB M0491S) as the HRT and injected along with crRNA, tracrRNA, and Cas9 enzyme into AMJ1438 animals (15), followed by isolation, rehomozygosing, and sequence verification as described above. Verified strains of independent isolates were designated as AMJ2065 and AMJ2066.

#### Genetic crosses

##### To place nre-1 in an unc-25p::gfp background

The *nre-1* gene has only been mapped to ∼3 map unit region surrounding *lin-15B* (43, 44), which also includes C08A9.3 (∼1.2 m.u. from *lin-15B*). Therefore, when performing crosses with *nre-1(hd20)*, we balanced the gene using mutations we introduced through genome editing into C08A9.3 to generate C650Y (A isoform) (AMJ1935), which includes disruption of a nearby SmaI site, or to generate Q49Stop (AMJ1761), which includes disruption of a nearby StyI site. To separate *nre-1* from *unc-119::gfp* in VH624 hermaphrodites, they were crossed with AMJ1761 males and cross progeny were identified by digesting amplified DNA with StyI. Homozygous mutants with the putative *nre-1* mutation were isolated using complete digestion by StyI. Concomitantly, loss of *unc-119::gfp* was followed by screening for loss of fluorescence using an Olympus MVX10 microscope. These *nre-1* hermaphrodites that have been separated from *unc-119::gfp* were then crossed with AMJ1935 males, which include a *unc-25p::gfp* transgene. Digestion with SmaI and gain of GFP fluorescence from *unc-25p::gfp* were used to isolate *nre-1(hd20); unc-25p::gfp* animals as above.

### Analysis of protein sequence and structure

#### Selection of SID-1 paralogs

A search of SID-1 protein against *C. elegans* proteins in the clusteredNR database using PSI-BLAST (73) identified three paralogs of SID-1: CHUP-1, C30E1.4, and C08A9.3. These results align with paralog annotations from DIOPT (74) reported by the Alliance of Genome Resources (75). These three paralogs were chosen for further study as potential RNAi import factors.

However, there additional proteins in *C. elegans* that share some homology with SID-1 and its paralogs. For example, BLASTP searches of C08A9.3 or C30E1.4 but not SID-1 identify the uncharacterized protein F39F10.5. Compared to full-length SID-1 paralogs F39F10.5 is short (163 residues compared to ∼694-776 residues of the full-length proteins). It is likely soluble (Deeploc2.1 probability = 0.8390), and is strongly predicted to be secreted (SignalP 6.0 (76) probability = 0.9998), aligning at the primary sequence and AlphaFold2 structure levels to the first jelly roll of the N-terminal ECD of full-length SID-1 proteins. In addition, a hypothetical protein, Y37H2C.1, was identified in a similarity search for CREST proteins (34). A BLASTP search of the longest coding sequence associated with this identifier has homology to CHUP-1, C08A9.3, C30E1.4, and F39F10.5 (composed of an ECD resembling that of SID-1 paralogs and six predicted transmembrane domains). Based on the structural divergence of these proteins from SID-1 and the classification of Y37H2C.1 as a pseudogene (77), we limited the scope of this study to the full-length SID-1 paralogs.

#### SID-1 phylogeny

SID-1 homologs were found by using PSI-BLAST (73) to query the *C. elegans* SID-1 against the metazoan genomic database published by (52), which represents all metazoan phyla. Sequences with a minimum e-value of 1e-5 and a minimum subject length of 600 amino acids were extracted from the database. Within each species, hit networks were constructed from an all-versus-all DIAMOND BLAST (78). Entries showing at least 85% amino-acid identity were connected by an edge in the graph, and the longest sequence in each subgraph was retained as the representative isoform. This final set of sequences was supplemented with CHUP and SID-1 homologs from *C. remanei*, *C. briggsae*, *C. brenneri*, *Brugia malayi*, and *Onchocerca volvus*. The sequences were aligned using MUSCLE (79) and trimmed using trimAl’s automatic1 setting (80). IQ-TREE 2 was used to perform a maximum likelihood phylogenetic analysis of the gene family (81). The IQ-TREE 2 model finder selected the LG+F+R7 model based on the Bayesian information criterion, and the evolutionary rates at each site in the multisequence alignment were estimated using the IQ-TREE 2 empirical Bayesian estimator. These rates were painted onto the AlphaFold2-predicted 3D structure (82) of SID-1 using ChimeraX (83). To reduce the influence of fast-evolving sites on the tree topology, sites in the fastest-rate category were removed from the alignment, and a final maximum-likelihood analysis with 1000 ultrafast bootstraps was generated using IQ-TREE 2 under LG+F+R7, which was again selected by the model finder. Because this gene family has undergone rapid sequence evolution, we report the bootstrap consensus tree rather than the maximum-likelihood tree inferred from the full alignment. The consensus tree provides a more conservative summary of the relationships that remain consistently supported when alignment sites are resampled.

To assess the distribution of SID-1 homologs across all Metazoa, a custom Python script was written to BLAST the *C. elegans* SID-1 protein to each metazoan class in RefSeq’s non-redundant database, and an e-value cutoff of 1e-5 was used (84). The amount of protein data in each metazoan class was queried using Entrez (85).

#### Descriptive measures of SID-1 paralogs

##### To generate SID-1 paralog and ortholog multiple sequence alignments and percent identity matrices

Protein sequences were extracted from UniProt (sequence IDs - SID-1 = Q9GZC8; SID-1 paralogs: CHUP-1 = Q9GYF0, C08A9.3b = H2KYK1, and C30E1.4 = O17334; SID-1 orthologs in nematodes: *C. briggsae* = A8X6T8, *C. brenneri* = G0MS59, and *C. remanei* = E3LP17; and CHUP-1 orthologs in nematodes: *C. briggsae* = A8XM97, *C. brenneri* = G0NFF0, and *C. remanei* = E3NDW8) or from the GenBank entry of the top BLAST result when either C08A9.3 or C30E1.4 is searched against the *C. briggsae, C, brenneri,* and *C. remanei* databases (in this case, the same protein was the top hit in each organism for either search: *C. briggsae =* ULT91948.1, *C. brenneri* = CAL2049129.1, and *C. remanei* = EFO97340.1). Relevant sequences were aligned using Clustal Omega (86). Resulting alignments were visualized using Jalview (87) and secondary structures were annotated using the AlphaFold2 SID-1 structure as input to JPred (88) in Jalview with additional manual annotations in Adobe Illustrator (v.29.8.11-30.8.1). Percent identity matrices calculated by Clustal Omega were imported into excel and colored by value using a conditional formatting function. In the case of SID-1 and its paralogs, both full-length and partial proteins (separated into regions) were aligned separately.

##### To visualize the distribution of calculated evolutionary rates

The fastest changing residues of SID-1 were identified by plotting the binned distribution of per residue estimated evolutionary rates (evolRates in 364 residues across the full protein, bin width = 1) and setting the threshold to the highest bin (evolRate >2.75). The binned evolutionary rates for both the full-length protein and the separated extracellular/transmembrane domains were plotted. These and residues proposed to interact with dsRNA (6) via either hydrogen bonding or ionic interactions with dsRNA were annotated on the SID-1 paralog and ortholog alignments using Adobe Illustrator.

##### Predictions of SID-1 family protein interactions

TM-align analysis of global structural similarity (https://aideepmed.com/TM-align/) (89) was performed by aligning a monomer derived from the 8XC1 cryo-EM structure with AlphaFold2 (82) predicted monomer structures of SID-1 and its paralogs, and are reported with respect to the length of the 8XC1 input structure. Amino acid composition of the extracellular domain was calculated using ProtPram (https://web.expasy.org/protparam/) (90), and the frequencies of positively charged residues at physiological pH were noted. To assess if each paralog is predicted to associate with dsRNA *in silico*, AlphaFold3 (91) (https://alphafoldserver.com/) was used to model interactions between the isolated ECD of each paralog and 105bp hp RNA corresponding to the sequence (GA)_25_GUCAG(UC)_25_ or 50 bp dsRNA with sense sequence corresponding to UACACACGAAUAAAAGAUAACAAAGAUGAGUAAAGGAGAAGAACUUUUCA in the presence of four magnesium ions where indicated. Three different seeds (1, 2, 3) were used for all predictions and the mean confidence metrics reported. To assess *in silico* if each SID-1 family protein could associate with itself and/or SID-1, full-length monomer proteins from the indicated Uniprot entries were used as AlphaFold3 inputs. Resulting structures were imported into ChimeraX and the command “alphafold contacts #1/A to #1/B maxPae 5 distance 6” was used to identify any atom pairs within 6Å with PAE < 5Å. The confidence metrics ipTM and pTM were reported as calculated by the AlphaFold3 server.

##### Vector Alignment Search Tool (VAST) comparisons

A SID-1 monomer derived from 8XC1 (6) was used to identify PDB entries with structural homology to SID-1 as detected by VAST (92). The medium redundancy subset of results for each structural subdomain (potentially non-contiguous) identified by VAST were entered as entry IDs to the advanced search function of the RCSB PDB database (https://www.rcsb.org/) (93) and the results were summarized by taxonomy as simplified groups of Eukaryotes, Bacteria, Archaea, Viruses, and Other. The sequences in each taxonomy group were plotted as a percentage of the total number of entries given by the PDB advanced search. The percentage of total sequences in the PDB database by taxonomy were extracted from PDB data distribution statistics (https://www.rcsb.org/stats/explore/taxonomy).

For the comparison of SID-1 and Orsay structures, the biological units associated with 8XC1 (6) and 4NWV (57) PDB entries were visualized on iCn3D (94, 95) after using the re-align selection tool for full proteins or subdomains of interest. TM-align and RMSD measures were presented along with graphical representations of the top two trimmed alignments.

### *In silico* pilot screen for confident SID-1:dsRNA AlphaFold3 predictions

Detailed scripts used for the analyses briefly described below are available on https://github.com/AntonyJose-Lab/Lowers_et_al_2026. JSON files containing amino acid sequences of the wild-type SID-1 extracellular domain (residues 1-321) or sequences corresponding to the SID-1 extracellular domain containing one to three of the residue changes K136R, H134K, H134R, H138K, H138R, Q65N, Q174N, Q192N, K299R, or K301R and the hpRNA sequence AUUGCGUAUCCGUUACGUUCGACGUUCGCAAUCGCAAUCGUCGAUCGAUCUUCAAGAGAGAUCGAUCGACGAUUGCGAUUGCGAACGUCGAACGUAACGGAUACGCAAU were generated using the script making_jsons_brd_only.py. AlphaFold3 (version 3.0.2) predictions for each the interaction of each variant with the hpRNA were run on a high-performance cluster (Zaratan at UMD) five times (seeds set from 1-5) using the scripts af3_multimer.sh and submit_all_af3.sh. Models with the highest ranking were evaluated in ChimeraX (83) using the script af3_buried_area_iptm.py. A cutoff criterion was designated for model consideration: SID-1:dsRNA atoms ≤ 6Å apart with predicted aligned error (PAE) ≤ 5Å. The solvent-excluded surface area (‘buriedarea’ in ChimeraX) between SID-1 and the hpRNA was calculated as an approximation of the interaction area and plotted against the interface predicted template modelling (ipTM) score as a measure of model confidence for the relative placement of the SID-1 extracellular domain unit and the hpRNA in R.

#### Microscopy

Animals were suspended in 5-12mM levamisole on coverslips before mounting on slides with ∼1mm thick 3% agarose pads. SID-1::mCherry and SUR-5::GFP imaging was performed at room temperature using a IX83 CSU-W1 spinning-disc (50µm pinhole) confocal microscope, with both fluorescent and DIC images collected for each plane. Images were acquired with an ORCA-Fusion BT back-thinned Gen-III sCMOS camera and an IX3-SSU motorized stage controlled with cellSens Dimension (v. 4.2). Assay-specific imaging conditions (lenses, binning, image series where applicable, and quantification strategies) are described below.

To image SUR-5::GFP, fluorescence was excited with a 100mW 488nm OBIS LS laser and collected with a D405/488/561/640 dichroic mirror and a B525/50 emission filter. To image SID-1::mCherry, fluorescence was excited with a 100mW 561nm OBIS LS laser and collected with a D405/488/561/640 dichroic mirror and a B617/73 emission filter.

Imaging of GFP fluorescence from *unc-25p::gfp* was performed at room temperature on a Nikon AZ100 widefield microscope, with both fluorescent and DIC images collected at each position. Images were acquired by a Prime BSI Express sCMOS camera controlled by NIS-Elements (v. 5.42.01). GFP was excited with a C-HGFI Intensilight Hg Illuminator (filter cube: 450 to 490nm excitation, 495nm dichroic, and 500 to 550nm emission).

The brightness and contrast of displayed images were identically adjusted using Fiji (NIH) for comparison.

### Feeding RNAi

Bacteria that express dsRNA under the control of an isopropyl β-D-1-thiogalactopyranoside (IPTG)-inducible promoter (RNAi bacteria) were grown in the presence of carbenicillin. Single colonies were inoculated in LB media containing 100µg/µL carbenicillin. The next day, 100µL bacterial culture was seeded onto NGM plates containing 25µg/mL carbenicillin and 1mM IPTG. The following day, either from three to fifteen L4 animals per seeded plate (for the *pos-1* feeds) or three L4 animals per seeded plate (for the *bli-1*, *unc-22*, and *gfp* feeds) were cultured on seeded plates in triplicate at 20°C.

For the *pos-1* feeds, parent animals were removed from the RNAi bacteria after ∼24 hr, then transferred each day for the scoring of progeny brood sizes relative to those of animals fed control RNAi. Specifically, L4s of each strain were fed on either *pos-1* dsRNA or L4440 dsRNA (control) expressing *E. coli* for 24 hours. Animals were then singled onto OP50 seeded plates and transferred to new plates every 24 hours while scoring each parent as alive with or without visible defects (bag-of-worms, protruding vulva, or externalized intestine), or dead. Four days after singling out, the numbers of animals laid by each parent in the ∼24 hr window spent on each plate that had progressed to adulthood were counted with the aid of a grid (a 35mm plate lid with sections).

For all *bli-1* feeds, parent animals were removed after ∼24 hr, and progeny were grown to adulthood prior to scoring. The number of adult animals that had fluid-filled swellings of the cuticle (blisters) were counted alongside the total number of adult animals on each plate and reported as a proportion.

For *unc-22* feeds, either parent animals were removed, and adults of the following generation were scored or parent animals were retained on the plate and L4s of the following generation were scored. For scoring, 5 animals were transferred into a fresh 5µL droplet of 3µM levamisole at a time and allowed to sit for 30″. Numbers of animals that twitched in levamisole during the subsequent 30″ period were counted and reported as a proportion of the total number of animals scored.

For *gfp* feeds, parents were retained on the plate and L4s of the following generation were imaged and scored. Specifically, animals at the L4 stage were imaged on AZ100 using an AZ-Plan Apo 4X objective lens (numerical aperture 0.40, working distance 20mm) without binning and neurons were quantified as segmented punctate using a Fiji macro (see https://github.com/AntonyJose-Lab/Lowers_et_al_2026).

### SUR-5::GFP silencing by neuronally expressed *gfp-*dsRNA

AMJ975, AMJ976, and AMJ978 animals from starved plates of worms 10, 15, and 20 days after the passaging of three L4 animals (to generate starved populations) were used to assess gene silencing in dauer animals. To isolate animals in the dauer stage, starved populations were washed into 1% SDS in M9 buffer and incubated for 30 minutes with periodic agitation (96), then transferred using a P10 micropipette to unseeded NGM plates before transferring to levamisole and mounting on slides. Slides were imaged using IX83 CSU-W1, with fluorescence from GFP collected as described above. A series of 45 images taken 0.5μm apart without binning were collected as Z-stacks using an UPLXAPO 60X objective lens (numerical aperture 1.3, working distance 0.3mm). Z-stacks were adjusted to the same brightness-contrast settings before manual scoring of intestinal nuclei throughout the stack. Animals designated as “on” had ≥1 visible nuclei in the anterior intestinal cells (first two rows).

### Quantification of fluorescence from SID-1::mCherry

Animals were imaged as young adults 22-26h after isolation at the L4 stage using IX83 CSU-W1 with the 60X objective and 561nm laser. The acquired Z-stacks (50 images taken 1μm apart, see Microscopy section) were quantified using Fiji (NIH). To avoid excessive contributions from autofluorescence, the anterior head region was imaged (middle of the posterior pharyngeal bulb to tip of nose). The edge of each animal was traced using the central plane of the DIC stack and transferred to sum projections, which were then subject to background subtraction (rolling circle = 50 pixels) and smoothing (gaussian blur σ = 1 pixel) before the fluorescence signal was measured within the ROI (Fiji (NIH) macros, see supplementary information).

### Semi-quantitative RT-PCR of *sid-1::mCherryΔpi* variants

#### RNA extraction

Three 35mm plates of worms per replicate of N2, AMJ1438, AMJ2145, AMJ2146, AMJ2065, AMJ2066, and AMJ1324 were collected as ∼75µL pellets suspended in M9 buffer in 1.5 mL tubes a day prior to the elimination of all bacteria on the plate, then combined with 250µL Trizol (Ambion #15596018). Samples were frozen in liquid nitrogen, thawed at room temperature, then mixed for one minute using a vortex after each thaw for three freeze-thaw cycles. A pestle (USA Scientific #1415-5390) was then used to manually homogenize each sample. Additional Trizol (750µL) was added and mixed with 0.2mL chloroform (Sigma C2432) before centrifugation for 15 minutes at 12000g and 4°C. After removing the supernatant to a fresh 1.5 ml tube, the chloroform extraction was repeated. After supernatant isolation, RNA was precipitated overnight in 0.5mL 100% isopropanol with 10µg glycogen at -20°C. After centrifugation for 30 minutes at 12,000g and 4°C, the resulting pellet was washed in cold 75% ethanol twice, then air dried and resuspended in 30µL nuclease-free water with a 10-minute incubation at room temperature and a 10-minute incubation at 60°C.

#### DNase treatment and re-purification

The full volume of RNA was treated with DNAse I (NEB #M0303) according to the manufacturer’s protocol. An acid phenol (Invitrogen #AM9720)-chloroform extraction was performed with a secondary chloroform extraction step. Precipitation, pellet washing, and RNA resuspension were performed as above. Quality and concentration were evaluated using a spectrometer (NanoVue Plus).

#### cDNA synthesis

For each RNA prep, superscript III reverse transcriptase (Invitrogen #18080044) was used to transcribe cDNA from 300ng RNA using gene-specific primers (P27 for *sid-1* and P28 for *tbb-2* loading control) in a 60-minute reaction according to the manufacturer’s protocol, including a reaction without reverse transcriptase for each primer/RNA sample combination (no RT control).

#### PCR

5µL of a 1:10 cDNA dilution was used for each PCR reaction of 30 cycles using Taq DNA polymerase (NEB). Primers P29 and P30 were used to amplify *sid-1*, while primers P31 and P32 were used to amplify *tbb-2.* A 1:1 mixture of PCR product and loading dye was run on a 2% agarose gel supplemented with GelRed (Biotium, #41003) to a final concentration of ∼1µM (1X).

### Statistical analyses

For results represented as proportions of populations, Wilson’s estimate with continuity correction (97, 98) was used to generate confidence intervals and p-values. For results represented as single-animal measurements, unpaired two-sample t-tests assuming unequal variance were performed. In cases of multiple hypothesis testing, Benjamini-Hochberg or Bonferroni corrections were performed as specified in figure legends. Statistical tests were performed using excel (version 16.101.3) or R (version 2023.09.1+494), and graphs were generated using R.

## Data Availability Statement

Scripts used for computation are available at https://github.com/AntonyJose-Lab/Lowers_et_al_2026. Raw data associated with all figures will be submitted to figshare. Additional raw data is available upon request to.

## Acknowledgments

We thank Mary Chey and members of the Jose lab for comments on the manuscript; Nathan Shugarts Devanapally for generating AMJ1438, AMJ1483, AMJ1324, and AMJ1402 used to amplify the homology repair template to place S536I in AMJ1438; and Sindhuja Devanapally for cloning *mCherryΔpi* into pSD6. VH624 was provided by the CGC, which is funded by NIH Office of Research Infrastructure Programs (P40 OD010440). We acknowledge the University of Maryland supercomputing resources (http://hpcc.umd.edu) made available for conducting AlphaFold3 predictions. Molecular graphics and analyses were performed with UCSF ChimeraX (R01-GM129325).

## Contributor Role Taxonomy: Author Contributions

AMJ: conceptualization, funding acquisition, supervision, methodology, writing – review & editing. VAL: investigation, data curation, formal analysis, visualization, funding acquisition, writing – original draft, and writing – review & editing. WCD: investigation, data curation, software, visualization, formal analysis, writing – original draft, and writing – review & editing. RAC: investigation, data curation, software, formal analysis, and writing – review & editing.

WCD performed the phylogenetic analysis of SID-1 and calculation of evolutionary rates. RAC performed the *in silico* AlphaFold3 screen of SID-1 variants and *in vivo* test of RNAi after incorporating the candidate amino acid change into SID-1::mCherry. VAL performed analyses of paralog knockout and mCherry fusion proteins after strain generation, where applicable. AMJ contributed to all analyses.

## Abbreviations

SID: (Systemic RNAi Defective)
*C. elegans*: (*Caenorhabditis elegans*)
ACK: (Activated Cdc42-associated Kinase)
NCK: (Non-Catalytic region of tyrosine Kinase)
RME-2: (Receptor Mediated Endocytosis-2)
S2 cells: (Schneider 2 cells)
CHUP-1: (Cholesterol uptake protein-1)
SIDT1: (SID1 transmembrane family member 1)
SIDT2: (SID1 transmembrane family member 2)
BLI-1: (BLIstered cuticle-1)
UNC-22: (UNCoordinated-22)
POS-1: (POsterior Segregation-1)
LIN-15B: (abnormal cell LINeage-15B)
ERI-1: (Enhanced RNAi-1)
RRF-3: (RNA-dependent RNA polymerase Family-3)
NRE-1: (Neuronal RNAi Efficient-1)
SUR-5: (SUppressor of activated let-60 Ras-1)
*C. briggsae*: (*Caenorhabditis briggsae*)
*C. brenneri*: (*Caenorhabditis brenneri*)
*C. remanei*: (*Caenorhabditis remanei*)
ECD: (Extracellular Domain)
TM: (Transmembrane)
DAF-2: (abnormal DAuer Formation-2) Zn (Zinc)
pLDDT: (Predicted Local Distance Difference Test)
ctrl.: (control)
CI: (Confidence Interval)
hpRNA: (hairpin RNA)
PAE: (Predicted Aligned Error)
ipTM: (interface predicted Template Modelling)
pTM: (predicted Template Modelling)
TM: (Template Modeling)
RMSD: (Root Mean Square Deviation)
a.u.: (arbitrary units)
Cas9: (CRISPR-associated protein 9)
crRNA: (CRISPR RNA)
tracrRNA: (trans-activating CRISPR RNA)
PSI-BLAST: (Position-Specific Iterative-Basic Local Alignment Search Tool)
BLASTP: (Protein Basic Local Alignment Search Tool)
evolRate: (evolutionary Rate)
IPTG: (IsoproPyl β-D-1-ThioGalactopyranoside)
DNase: (DeoxyriboNuclease)
cDNA: (complementary DNA)
TBB-2: (TuBulin, Beta)
RT: (Reverse Transcriptase)
HRT: (Homology Repair Template)
H-bond: (Hydrogen bond)
CREST: (alkaline Ceramidase, PAQR receptor, Per1, SID-1 and TMEM8)
VAST: (Vector Alignment Search Tool)
PDB: (Protein Data Bank)

