## Supplementary_Information for "SID-1, unlike its paralogs, supports import of double-stranded RNA and mutating its residues can alter its levels *in vivo*"

[*]Corresponding author. Email: amjose@umd.edu


This file includes:

- 5 supplemental tables
- 9 supplemental figures

### Supplemental Tables

**Table S1. SID-1 paralog predicted monomers and ECD composition**

| AlphaFold2 monomer structure | TM score[1] | ECD residues | R/K/H % | AlphaFold3 predicted[2] interaction of ECD with hpRNA/dsRNA | | | |
|---|---|---|---|---|---|---|---|
| | | | | ions | pTM | ipTM | atom pairs[3] |
| SID-1 (Q9GZC8) | 0.90 | 1-312 | 16.0% | none | 0.49/0.63 | 0.18/0.40 | 0/0 |
| | | | | $4xMg^{2+}$ | 0.58/0.78 | 0.32/0.78 | 0/78.3 |
| CHUP-1 (Q9GYF0) | 0.83 | 1-265 | 10.9% | $4xMg^{2+}$ | 0.67/0.67 | 0.37/0.30 | 0/0 |
| C08A9.3b (H2KYK1) | 0.85 | 1-272 | 10.6% | $4xMg^{2+}$ | 0.61/0.64 | 0.10/0.21 | 0/0 |
| C30E1.4 (O17334) | 0.85 | 1-276 | 12.3% | $4xMg^{2+}$ | 0.61/0.63 | 0.10/0.20 | 0/0 |
| SIDT1 (Q9NXL6-1) | 0.83 | 1-302 | 11.3% | $4xMg^{2+}$ | 0.60/0.61 | 0.12/0.23 | 0/0 |
| SIDT2 (Q8NBJ9-1) | 0.83 | 1-288 | 11.1% | $4xMg^{2+}$ | 0.66/0.65 | 0.37/0.22 | 0.3/0 |

[1]TM-align was performed with a SID-1 monomer from the 8XC1 cryo-EM structure

[2]Mean values for ipTM and pTM from three runs.

[3]Mean numbers constrained to within 6Å with PAE < 5Å by protein interactions with RNA

**Table S2. Predicted homodimers and heterodimers for SID-1 family proteins**

| Dimer AlphaFold3 input (mean of seeds 1-3) | pTM | ipTM | atom pairs between proteins within 6Å and with PAE < 5Å |
|---|---|---|---|
| SID-1:SID-1 | 0.69 | 0.65 | 217 |
| CHUP-1:CHUP-1 | 0.79 | 0.75 | 257 |
| C08A9.3b:C08A9.3b | 0.71 | 0.62 | 73 |
| C30E1.4:C30E1.4 | 0.68 | 0.62 | 92 |
| SID-1:CHUP-1 | 0.69 | 0.61 | 13 |
| SID-1:C08A9.3b | 0.67 | 0.56 | 0 |
| SID-1:C30E1.4 | 0.68 | 0.60 | 0 |
| SIDT1:SIDT1 | 0.78 | 0.76 | 208 |

| | | | |
|---|---|---|---|
| SIDT2:SIDT2 | 0.79 | 0.78 | 231 |
| SIDT1:SIDT2 | 0.77 | 0.76 | 203 |

**Table S3. Strains generated using genome editing**

| Strain<br>(allele introduced) | HRT;<br>crRNA;<br>primers | Shorthand and generation |
|---|---|---|
| AMJ1684<br>(*jam276*) | H1;<br>R1;<br>P1<br>P2 | *chup-1[W28*] X.*<br><br>A *chup-1* mutation in an N2 background. Disruption of a BstXI restriction enzyme site was used for genotyping. |
| AMJ1685<br>(*jam277)* | | |
| AMJ1686<br>(*jam278)* | | |
| AMJ1324<br>(*jam113)* | H2;<br>R2;<br>R3<br>P3<br>P4<br>P5 | *sid-1(del)* V.<br><br>A *sid-1* deletion in a N2 background Triplex PCR was used for genotyping. Generation reported in (15) |
| AMJ1687<br>(*jam279)* | H1;<br>R1;<br>P1<br>P2 | *sid-1(del) V; chup-1[W28] X.*<br><br>A *chup-1* mutation in an AMJ1324 background. Disruption of a BstXI restriction enzyme digestion site was used for genotyping. |
| AMJ1688<br>(*jam280)* | | |
| AMJ1689<br>(*jam281)* | | |
| AMJ1697<br>(*jam284)* | H3;<br>R4;<br>P6<br>P7 | *C30E1.4[S45*] X.* |
| AMJ1698<br>(*jam285)* | | |

| | | |
|---|---|---|
| AMJ1699<br>(*jam286)* | | A *C30E1.4* mutation in a N2 background. Disruption of a Hpy99i restriction enzyme digestion site was used for genotyping. |
| AMJ1700<br>(*jam287)* | H3;<br>R4;<br>P6<br>P7 | *sid-1(del) V; C30E1.4[S45*] X.*<br><br>A *C30E1.4* mutation in an AMJ1324 background. Disruption of a Hpy99i restriction enzyme digestion site was used for genotyping. |
| AMJ1701<br>(*jam288)* | | |
| AMJ1702<br>(*jam289)* | | |
| AMJ1703<br>(*jam290)* | H3;<br>R4;<br>P6<br>P7 | *chup-1[W28*] C30E1.4[S45*]* X.<br><br>A *C30E1.4* mutation in an AMJ1684 background. Disruption of a Hpy99i restriction enzyme digestion site was used for genotyping. |
| AMJ1704<br>(*jam291)* | | |
| AMJ1705<br>(*jam292)* | | |
| AMJ1706<br>(*jam293*) | H3;<br>R4;<br>P6<br>P7 | *sid-1(del) V; chup-1[W28*] C30E1.4[S45*] X.*<br><br>A *C30E1.4* mutation in an AMJ1687 background. Disruption of a Hpy99i restriction enzyme digestion site was used for genotyping. |
| AMJ1707<br>(*jam294*) | | |
| AMJ1708<br>(*jam295*) | | |
| AMJ1761<br>(*jam309)* | H4;<br>R5;<br>P8<br>P9 | *C08A9.3a[Q49*] X.*<br><br>A *C08A9.3* mutation in a N2 background. Disruption of a StyI restriction enzyme digestion site was used for genotyping. |
| AMJ1762<br>(*jam310)* | | |
| AMJ1763<br>(*jam311)* | | |
| AMJ1764<br>(*jam312*) | H4;<br>R5; | *chup-1[W28*] C08A9.3a[Q49*] X.* |

| | | |
|---|---|---|
| AMJ1765<br>(*jam313)* | P8<br>P9 | A *C08A9.3* mutation in an AMJ1684 background. Disruption of a StyI restriction enzyme digestion site was used for genotyping. |
| AMJ1772<br>(*jam314)* | H4;<br>R5;<br>P8<br>P9 | *C30E1.4[S45*] C08A9.3a[Q49*]* X.<br><br>A *C08A9.3* mutation in an AMJ1699 background. Disruption of a StyI restriction enzyme digestion site was used for genotyping. |
| AMJ1773<br>(*jam315)* | | |
| AMJ1774<br>(*jam316)* | | |
| AMJ1775<br>(*jam317)* | H4;<br>R5;<br>P8<br>P9 | *chup-1[W28*] C30E1.4[S45*] C08A9.3a[Q49*] X.*<br><br>A *C08A9.3* mutation in an AMJ1703 background. Disruption of a StyI restriction enzyme digestion site was used for genotyping. |
| AMJ1776<br>(*jam318)* | | |
| AMJ1777<br>(*jam319)* | | |
| AMJ1785<br>(*jam334)* | H2;<br>R2<br>R3;<br>P3<br>P4<br>P5 | *sid-1(jam333) V; chup-1[W28*] C08A9.3a[Q49*] X.*<br><br>A *sid-1* deletion in an AMJ1764 background. Triplex PCR was used for genotyping. |
| AMJ1786<br>(*jam335)* | | |
| AMJ1787<br>(*jam336)* | H2;<br>R2<br>R3;<br>P3<br>P4<br>P5 | *sid-1(del) V; C30E1.4[S45*] C08A9.3a[Q49*] X.*<br><br>A *sid-1* deletion in an AMJ1772 background. Triplex PCR was used for genotyping. |
| AMJ1788<br>(*jam337)* | | |
| AMJ1789<br>(*jam338)* | | |
| AMJ1790<br>(*jam339)* | H2;<br>R2<br>R3;<br>P3 | *sid-1(del) V; chup-1[W28*] C30E1.4[S45*] C08A9.3a[Q49*] X.* |
| AMJ1791<br>(*jam340)* | | |

| | | |
|---|---|---|
| AMJ1792<br>(*jam341)* | P4<br>P5 | A *sid-1* deletion in an AMJ1775 background. Triplex PCR was used for genotyping. |
| AMJ1809<br>(*jam348)* | H2;<br>R2<br>R3;<br>P3<br>P4<br>P5 | *sid-1(del) V; C08A9.3a[Q49*] X.*<br><br>A *sid-1* deletion in an AMJ1761 background. Triplex PCR was used for genotyping. |
| AMJ1810<br>(*jam349)* | | |
| AMJ1811<br>(*jam350*) | | |
| AMJ1935<br>(*jam402)* | H5;<br>R6;<br>P10<br>P11 | *juIs73 III*; *C08A9.3a[C650Y] X.*<br><br>A *C08A9.3* mutation in an AMJ8 background. Disruption of a SmaI restriction enzyme digestion site was used for genotyping. |
| AMJ1936<br>(*jam403)* | | |
| AMJ2071<br>(*jam498)* | H6;<br>R7;<br>P12<br>P13 | *juIs73 III; lin-15B(spl.) X.*<br><br>A *lin-15B* mutation in an AMJ8 background.<br>The introduction of a DraIII restriction enzyme digest site was used for genotyping[†]. |
| AMJ2072<br>(*jam499)* | | |
| AMJ2111<br>(*jam524)* | H5;<br>R6;<br>P10<br>P11 | *juIs73 III; lin-15B(spl.) C08A9.3[C650Y] X.*<br><br>A *C08A9.3* mutation in an AMJ2072 background. Disruption of a SmaI restriction enzyme digestion site was used for genotyping. |
| AMJ2112<br>(*jam525)* | | |
| AMJ1850<br>(*jam371)* | P14-P15 amplicon;<br>R8;<br>P16<br>P17<br>P18 | SID-1::mCherry after R364 V.<br><br>A *sid-*1 fusion in a N2 background. Triplex PCR was used for genotyping |
| AMJ2065<br>(*jam492)* | P19-P20 amplicon;<br>R9;<br>P21<br>P22 | SID-1[S536I]::mCherry after A399 V.<br><br>A *sid-1* mutation in an AMJ1438 background. Disruption of a BfaI restriction enzyme digest site was used for genotyping. |
| AMJ2066<br>(*jam493)* | | |

| | | |
|---|---|---|
| AMJ2145<br>(*jam543)* | H7;<br>R10;<br>P23<br>P24 | SID-1[R172W/A173T]::mCherry after A399 V.<br><br>A *sid-1* mutation in an AMJ1438 background. Disruption of an ApaI digest site is disrupted was used for genotyping. |
| AMJ2146<br>(*jam544)* | | |
| AMJ2164<br>(*jam549)* | H8;<br>R11;<br>P25<br>P26 | SID-1[Q65N]::mCherry after A399 V.<br><br>A *sid-1* mutation in an AMJ1438 background. Disruption of a MluCI digest site was used for genotyping. |
| AMJ2166<br>(*jam551)* | | |
| AMJ1402<br>(*jam160)* | H9;<br>R9;<br>P19<br>P22 | SID-1[S536I] V.<br><br>A *sid-1* mutation in a N2 background. Disruption of a BfaI digest site was used for genotyping. |

[†]For genome-edited *lin-15B* alleles, we could not obtain clean sanger sequencing reads for the silent mutation introduced a few bases downstream to facilitate genotyping by DraIII digestion, consistent with incomplete DraIII digests observed.

**Table S4. RNA oligonucleotides**

| Used to generate | Oligo designation | Sequence |
|---|---|---|
| *chup-1[W28*]* | R1 | /AltR1/rUrArCrArCrCrArCrArUrCrCrCrArUrUrUrCrGrCrGrUrUrUrUrArGrArGrCrUrArUrGrCrU/AltR2/ |
| *sid-1(del)* | R2 | /AltR1/rUrGrArArArUrArUrGrArArArArArCrCrGrGrArUrGrUrUrUrUrArGrArGrCrUrArUrGrCrU/AltR2/ |
| *sid-1(del)* | R3 | /AltR1/ArUrUrGrUrGrArArCrCrUrGrGrArArArArArUrGrGrUrUrUrUrArGrArGrCrUrArUrGrCrU/AltR2/ |
| *C30E1.4[S45*]* | R4 | /AltR1/rCrArGrUrGrArArUrArArCrGrArCrGrUrGrArUrArGrUrUrUrUrArGrArGrCrUrArUrGrCrU/AltR2/ |
| *C08A9.3[Q49* in isoform A or Q94* in isoform B]* | R5 | /AltR1/rCrCrArCrGrCrArUrArCrArArUrCrUrCrArCrCrArGrUrUrUrUrArGrArGrCrUrArUrGrCrU/AltR2/ |

| | | |
| --- | --- | --- |
| *C08A9.3[C650Y in isoform A or C695Y in isoform B]* | R6 | /AltR1/rCrArArUrArUrGrGrArUrUrGrUrGrUrUrCrUrCrCrGrUrUrUrUrArGrArGrCrUrArUrGrCrU/AltR2/ |
| *lin-15B(2769-1G>A)* | R7 | /AltR1/rGrUrCrArCrArCrGrArUrGrCrCrUrGrArArArArUrGrUrUrUrUrArGrArGrCrUrArUrGrCrU/AltR2/ |
| SID-1::mCherry after R364 | R8 | AltR1/rUrCrCrGrUrCrUrGrArGrCrArArCrGrGrGrArCrArGrUrUrUrUrArGrArGrCrUrArUrGrCrU/AltR2/ |
| SID-1[S536I]::mCherry after A399;<br>SID-1[S536I] | R9 | /AltR1/rArCrUrGrGrGrGrCrArArArUrArUrGrArUrArArGrGrUrUrUrUrArGrArGrCrUrArUrGrCrU/AltR2/ |
| SID-1[R172W/A173T]::mCherry after A399 | R10 | /AltR1/rUrCrArUrGrUrGrArCrUrCrArUrUrUrGrGrArUrCrGrUrUrUrUrArGrArGrCrUrArUrGrCrU/AltR2/ |
| SID-1[Q65N]::mCherry after A399 | R11 | /AltR1/rUrGrArArArCrUrUrUrGrArUrCrUrArArUrUrCrCrGrUrUrUrUrArGrArGrCrUrArUrGrCrU/AltR2/ |

**Table S5. DNA oligonucleotides**

| Used for: | Oligo designation | Sequence |
| --- | --- | --- |
| *chup-1[W28*]* HRT | H1 | AGAAATCAATCGCCACAAGTAATACCAGCGAAATGAGATGTGGTGTACGAAAAAGAAACT |
| *sid-1(del)* HRT | H2 | TTTCACTATCAGTGGCTTCACCTGTCTTATCACTGCTTCTTGTATACTGAACGACGTTAAACACATCTCACTTTAACATTTAGAAATTAAAACTCCTCATCGGTTTTTCATATTTCAACTTTTTCTCCTGCCTTAATACGTAGCCCGATCTCTCATTTCTTCATGTTTTAAGAACTTTCTGAATCTATGTAATTAGTTGG |

| | | |
|---|---|---|
| *C30E1.4[S45*]* HRT | H3 | CACCAATTTAACTACAAAAGGAGACCTTATCACGTAGTTATTCACTGTTCATTTGGAAAA |
| *C08A9.3[Q49* in isoform A and Q94* in isoform B]* HRT | H4 | CATATTCCAGCTCCCACGCATACAATCTCACTAAGGAAAAGAATTTCAATATTGGTTCGC |
| *C08A9.3[C650Y in isoform A and C695Y in isoform B]* HRT | H5 | GCCAAATCCCGTCAGCTCAATATGGATTATGTTCTCCCAGGAATTGACTTGAACGACCTGCGGCATTAC |
| *lin-15B(2769-1G>A)* HRT | H6 | CTGAACCTCAGTTTCATTTCCAATTTTCAAGCACCGTGTGACTATGGAATTCCAGAAGCG |
| SID-1[R172W/A173T] HRT | H7 | TATAGGCTTCATGTGACTCATTTGGATTGGACGCAATATGATTTTCTGAAGTTCAAGACG |
| SID-1[Q65N] HRT | H8 | ACACAGTCCATGTCCTTCGCCTGGAGTTAGATAATAGTTTCATATTAGATTTAACCAAAG |
| SID-1[S536I] | H9 | TTTCATGGTTTTGCAATCAATTGCTATTGCGACTTATCATATTTGCCCCAGTGATGTGGCTTTTCAGTTT |
| *chup-1[W28*]* genotyping | P1 | CGAGCTGTGGATTATCGGATTTTTC |
| *chup-1[W28*]* genotyping | P2 | ATCAACAATTAGGGGAACCTGAG |
| *sid-1(del)* genotyping | P3 | TAAGATTCAGTGCGCGTTGTG |
| *sid-1(del)* genotyping | P4 | AACACCAGATCACTGCGTAGAG |
| *sid-1(del)* genotyping | P5 | ACTCGGCTTCTTCGGTTCC |
| *C30E1.4[S45*]* genotyping | P6 | GTATTTTTGAGGTGTTTGCCAGG |
| *C30E1.4[S45*]* genotyping | P7 | TAGCATTGCACTGATAGCTTTCG |

| | | |
|---|---|---|
| *C08A9.3[Q49* in isoform A and Q94* in isoform B]* genotyping | P8 | GACTTTCCTGCTCGTTTTGC |
| *C08A9.3[Q49* in isoform A and Q94* in isoform B]* genotyping | P9 | CCTGAGAATCTTCTAACTCACCC |
| *C08A9.3(C650Y in isoform A and C695Y in isoform B)* genotyping | P10 | GCGATCATTTGTCTTGGAAGAG |
| *C08A9.3(C650Y in isoform A and C695Y in isoform B)* genotyping | P11 | GGTTCCTATGGTGGATCTAGG |
| *lin-15B(spl.)* genotyping | P12 | CAAATTGGAACCACTGGACG |
| *lin-15B(spl.)* genotyping | P13 | GAAGCAATAATGTGTGGACGGAG |
| SID-1::mCherry after R364 HRT amplification | P14 | CTTATCTCATTTTCTCCAGTTCCGTCTGAGCAACGGATGGTCTCCAAGGGAGAGGA |
| SID-1::mCherry after R364 HRT amplification | P15 | GTATTCTGCTGCTCATCATGGCTCAAATCCATGTCGCCACTACCTGATCCCTTGT |
| SID-1::mCherry after R364 genotyping | P16 | CCGAATCTTCGTCTTCATAGCTC |
| SID-1::mCherry after R364 genotyping | P17 | TGACGGATCCCTCCATGTG |
| SID-1::mCherry after R364 genotyping | P18 | TTGAATTTCCCGGTTTCCCTC |
| SID-1[S536I] HRT amplification for the AMJ1438 background | P19 | ATGTAGAAGAGGCCGTCATG |

| | | |
|---|---|---|
| and genotyping in the N2 background | | |
| SID-1[S536I] HRT amplification | P20 | TCGCCGAATACCTAATGAGACC |
| SID-1[S536I] genotyping | P21 | GGCCATTGGGAGAACTTCG |
| SID-1[S536I] genotyping | P22 | GCTCCGCCTCAAATTGTTGG |
| SID-1[R172W/A173T] genotyping | P23 | CACCTTCGCCAATTATCACCTC |
| SID-1[R172W/A173T] genotyping | P24 | CCGGCACAGTTATCAGATTTG |
| SID-1[Q65N] genotyping | P25 | ATCACCTCAAGTAACAGCTC |
| SID-1[Q65N] genotyping | P26 | CCTATCCTGTGCCTCTTTC |
| Reverse transcription of *sid-1* | P27 | CAGGCATGGCTTGTTGAGTG |
| Reverse transcription of *tbb-2* | P28 | CGTGGCACATACTTTCCGTTGTTG |
| *sid-1* transcript detection | P29 | ACGCCGTGCATCCAAGTTAT |
| *sid-1* transcript detection | P30 | CGCCGCAGATCTCGTCCAAT |
| *tbb-2* transcript detection | P31 | GTCATCTCCGACGAGCAC |
| *tbb-2* transcript detection | P32 | TTCCGTTGTTGGCTTCGTTG |

### Supplemental Figures and Figure Legends

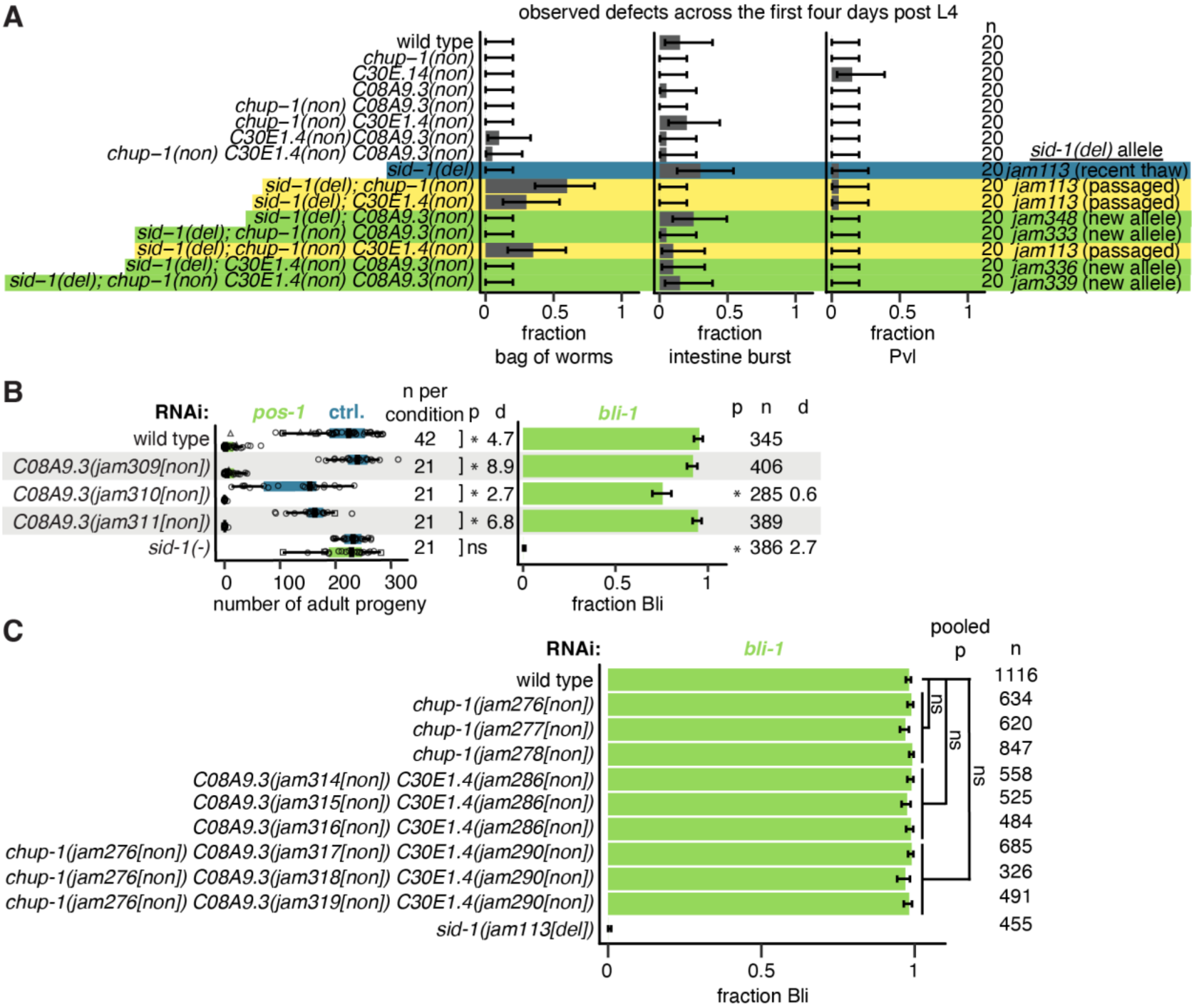



**Figure S1. Modest changes in RNA silencing observed for some paralogs are not reproducible. A**, Bar graphs show the frequency of defects (progeny hatching inside the parent [bag-of-worms], extruded intestines, or protruding vulva) seen during the first four days of adulthood in the parents of broods plotted in Fig. 1C. Different alleles with a *sid-1* deletion that were either passaged for a long time (*jam113*; yellow), or freshly thawed (*jam113*; blue), or independently isolated (*jam333*, *jam336*, *jam339* and *jam348*; green) are highlighted. Number of parents assayed (n) and error bars (as in Fig. 1C, middle) are indicated. **B** and **C**, Re-examination of the impact of mutating *C08A9.3(non)* on feeding RNAi using multiple alleles (B) and of strains that showed a modest increase in *bli-1* silencing in Fig. 1C (C). Box plot and bar graphs are as in Fig. 1C, left and middle, respectively. In (B), stats are as in Fig. 1C. In (C), significance (pooled p) was assessed after combining results from multiple alleles of the same genotype. Related to Fig. 1.

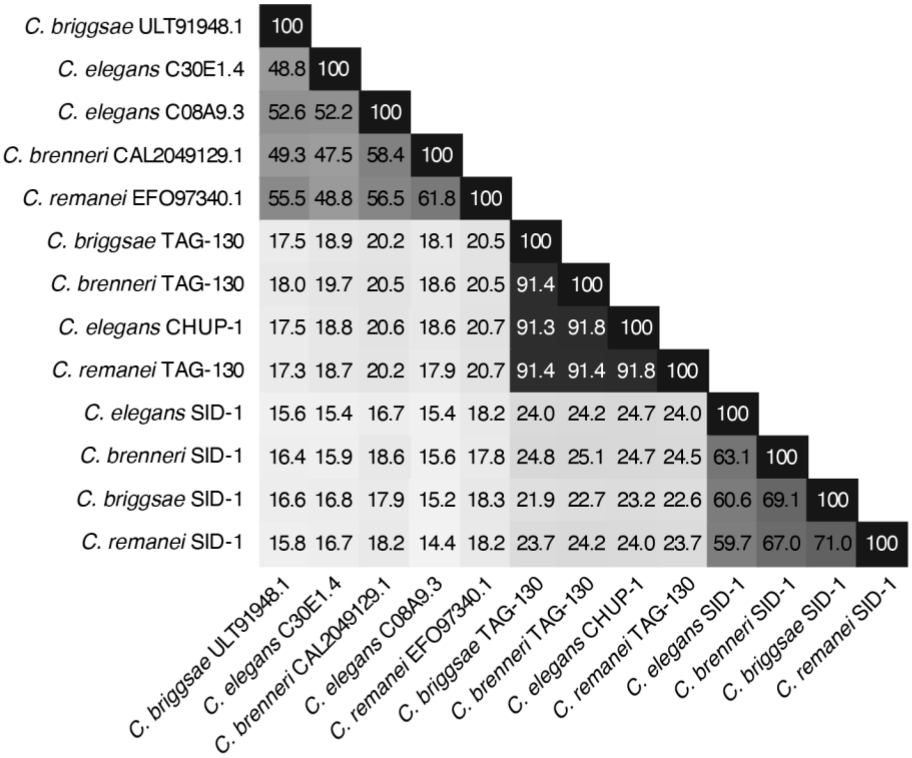

| | *C. briggsae* ULT91948.1 | *C. elegans* C30E1.4 | *C. brenneri* CAL2049129.1 | *C. elegans* C08A9.3 | *C. remanei* EFO97340.1 | *C. briggsae* TAG-130 | *C. brenneri* TAG-130 | *C. elegans* CHUP-1 | *C. remanei* TAG-130 | *C. elegans* SID-1 | *C. brenneri* SID-1 | *C. briggsae* SID-1 | *C. remanei* SID-1 |
|---|---|---|---|---|---|---|---|---|---|---|---|---|---|
| *C. briggsae* ULT91948.1 | 100 | | | | | | | | | | | | |
| *C. elegans* C30E1.4 | 48.8 | 100 | | | | | | | | | | | |
| *C. elegans* C08A9.3 | 52.6 | 52.2 | 100 | | | | | | | | | | |
| *C. brenneri* CAL2049129.1 | 49.3 | 47.5 | 58.4 | 100 | | | | | | | | | |
| *C. remanei* EFO97340.1 | 55.5 | 48.8 | 56.5 | 61.8 | 100 | | | | | | | | |
| *C. briggsae* TAG-130 | 17.5 | 18.9 | 20.2 | 18.1 | 20.5 | 100 | | | | | | | |
| *C. brenneri* TAG-130 | 18.0 | 19.7 | 20.5 | 18.6 | 20.5 | 91.4 | 100 | | | | | | |
| *C. elegans* CHUP-1 | 17.5 | 18.8 | 20.6 | 18.6 | 20.7 | 91.3 | 91.8 | 100 | | | | | |
| *C. remanei* TAG-130 | 17.3 | 18.7 | 20.2 | 17.9 | 20.7 | 91.4 | 91.4 | 91.8 | 100 | | | | |
| *C. elegans* SID-1 | 15.6 | 15.4 | 16.7 | 15.4 | 18.2 | 24.0 | 24.2 | 24.7 | 24.0 | 100 | | | |
| *C. brenneri* SID-1 | 16.4 | 15.9 | 18.6 | 15.6 | 17.8 | 24.8 | 25.1 | 24.7 | 24.5 | 63.1 | 100 | | |
| *C. briggsae* SID-1 | 16.6 | 16.8 | 17.9 | 15.2 | 18.3 | 21.9 | 22.7 | 23.2 | 22.6 | 60.6 | 69.1 | 100 | |
| *C. remanei* SID-1 | 15.8 | 16.7 | 18.2 | 14.4 | 18.2 | 23.7 | 24.2 | 24.0 | 23.7 | 59.7 | 67.0 | 71.0 | 100 |

**Figure S2. CHUP-1/TAG-130 orthologs share more similarity than orthologs of SID-1, C08A9.3, or C30E1.4 in *Caenorhabditis* nematodes.** Matrix comparing percent identities of annotated SID-1 and CHUP-1 orthologs (99) or the top BLASTP hit of C30E1.4 and C08A9.3b (same hit for both) against the genome of indicated species calculated using a Clustal Omega alignment (86).

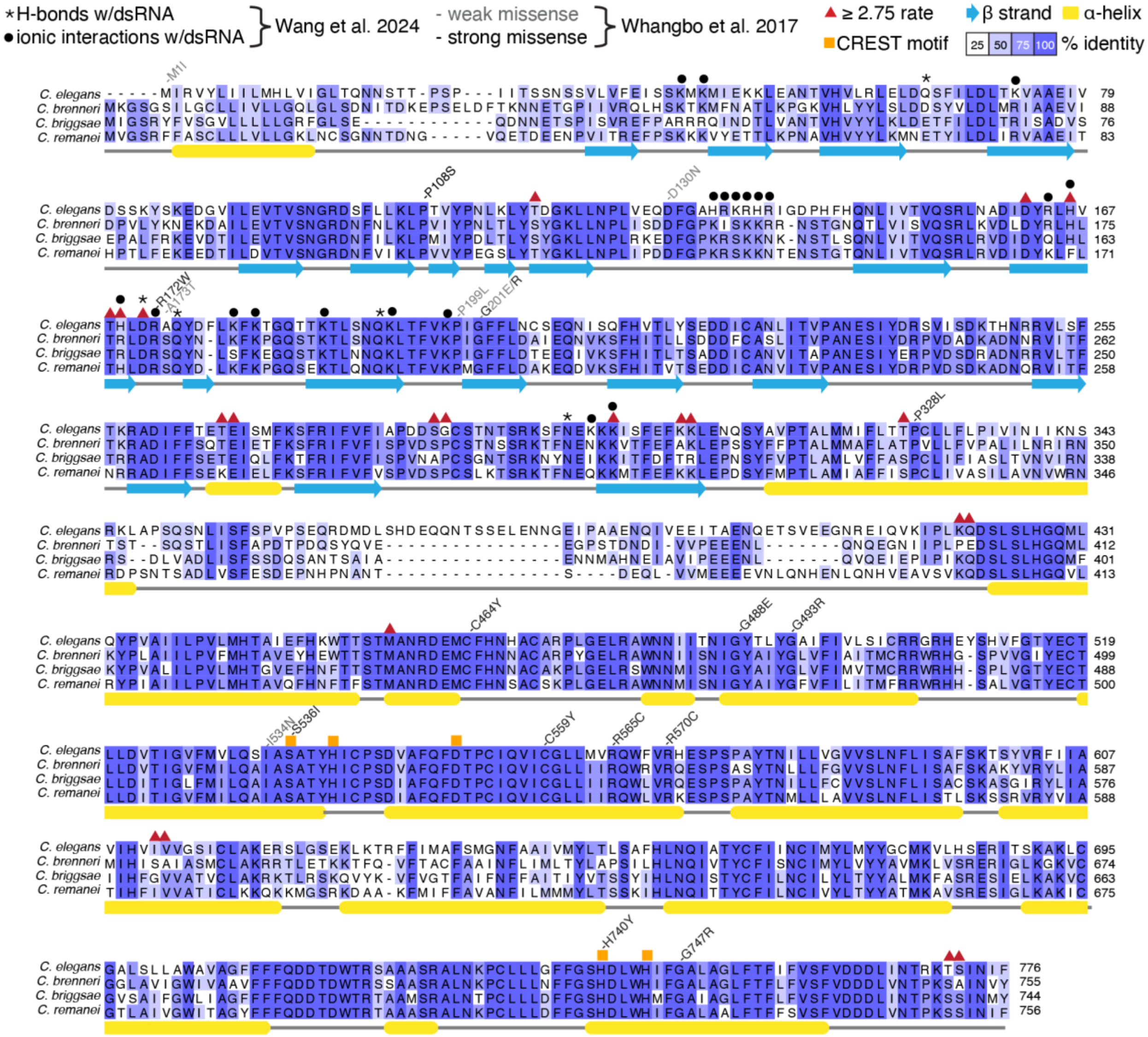


**Figure S3. Multiple sequence alignment of SID-1 and orthologous sequences from *Caenorhabditis* nematodes.** Sequences of SID-1 proteins from *C. elegans, C. brenneri, C. briggsae, and C. remanei* were aligned and annotated. Residues are shaded purple by the number of proteins with that residue. SID-1 features from the literature are indicated: asterisk, H-bonds with dsRNA (6); black circle, potential ionic interactions with dsRNA (31); orange square, H3-S-D residues of the CREST motif (34); mutations identified using a genetic screen (grey, weak (31); black, strong (31)); predicted secondary structures (blue arrow, β-strand; yellow bar, α-helix); and fast-evolving residues (red triangle, ≥ 2.75 rate) as calculated in this study are highlighted.

**A**

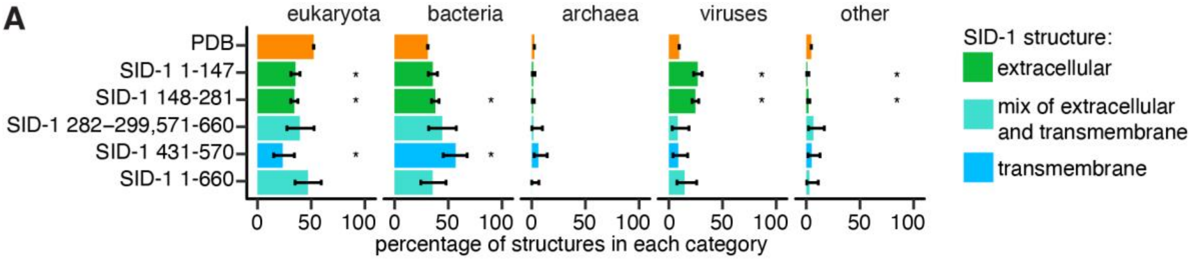


**B**

| input pair | | alignment scores | | overlaid residues | |
|---|---|---|---|---|---|
| 8XC1 | 4NWV | RMSD (Å) | TM | SID-1 | Orsay |
| region 1 | region 1 | 3.86 | 0.56 | 43-173 | 52-207 |
| region 1 | full protein | 3.86 | 0.56 | 43-173 | 52-207 |
| full protein | region 1 | 3.93 | 0.44 | 42-173 | 53-207 |
| region 2 | region 1 | 3.67 | 0.58 | 182-310 | 49-205 |
| region 2 | full protein | 4.11 | 0.54 | 182-311 | 50-205 |
| full protein | region 2 | 5.20 | 0.36 | 515-765 | 228-360 |
| regions 3-5 | full protein | 7.14 | 0.25 | 425-677 | 46-370 |
| full protein | full protein | 7.58 | 0.28 | 85-735 | 39-384 |

**C**

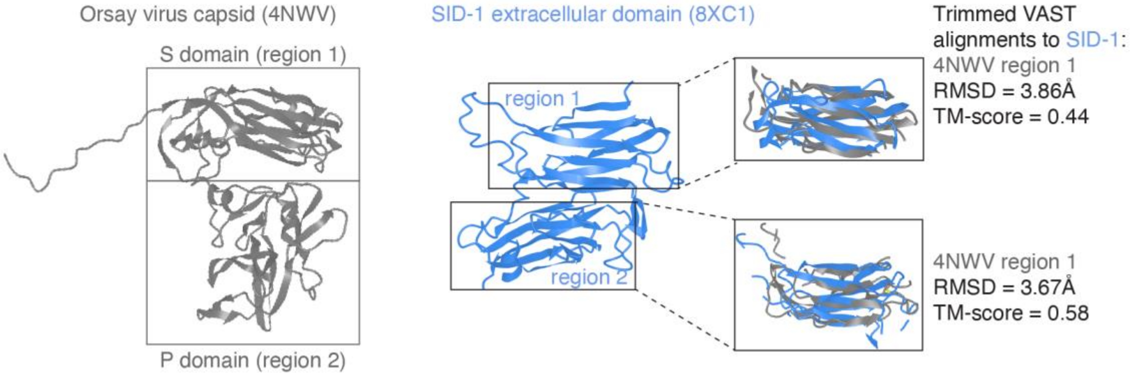


**Figure S4. The extracellular domain of SID-1 resembles viral coat proteins. A,** Bar graph showing the results of Vector Alignment Search Tool (VAST) search using a SID-1 monomer from the cryo-EM structure 8XC1. Percentages of taxonomic designations of identified similar structures for each ‘domain’ and of PDB-wide designations are shown. Asterisks indicate significant ($P<0.05$; Wilson’s estimate with Bonferroni and continuity corrections) increases or decreases when compared with PDB-wide percentages. **B,** Table summarizing VAST alignment scores for different regions (as designated by iCn3d) of SID-1 (8XC1 (6)) and two regions of the Orsay virus capsid protein (4NWV (57)). **C,** Regions of Orsay virus capsid (left), SID-1 extracellular domains (middle) and overlay of aligned structures for each region of SID-1 (right). Jelly roll domains (56) such as the two that make up the SID-1 ECD (26, 100) are a widespread motif among viral capsids (101, 102). Related to Figure 4.

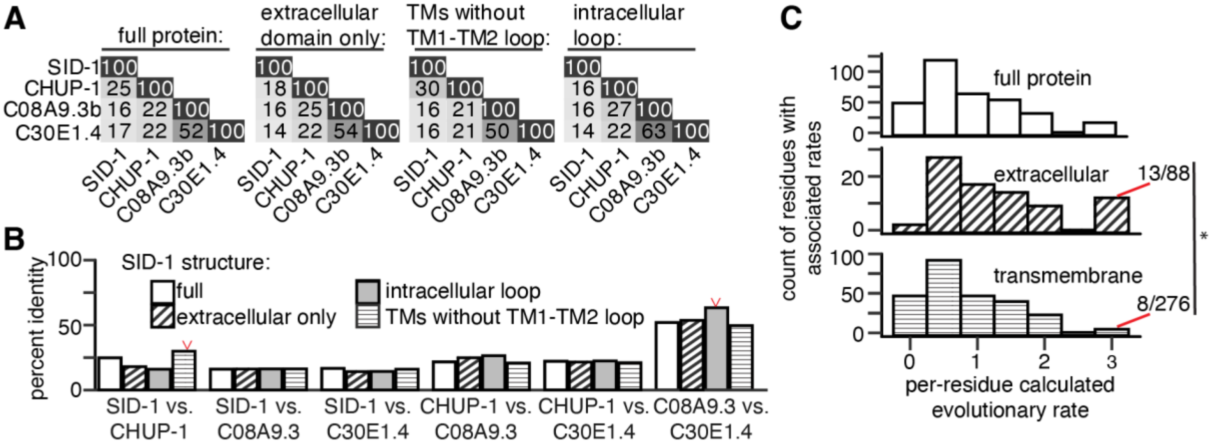



**Figure S5. SID-1 and its paralogs share different levels of sequence identity in different subregions**. **A,** Matrices comparing percent identities of full-length, N-terminal extracellular region, transmembrane domains (TMs), or intracellular loop between TM1 and TM2 of SID-1 and its paralogs calculated using a Clustal Omega alignment (86). **B,** Bar graph showing percent identities as calculated in (A) grouped by proteins compared and colored by region. Arrowheads indicate regions of relatively higher identity. **C,** Bar graphs showing distributions of evolutionary rates for residues (as in Fig. 4B) in the full protein, extracellular domain, or transmembrane domains (including loops) of SID-1. Asterisks indicate significant differences ($P<0.05$, Wilson’s estimate with continuity correction) between proportions of residues with the fastest rates of evolution ($\geq 2.75$) in the extracellular domain versus the rest of the protein. Related to Figure 4.

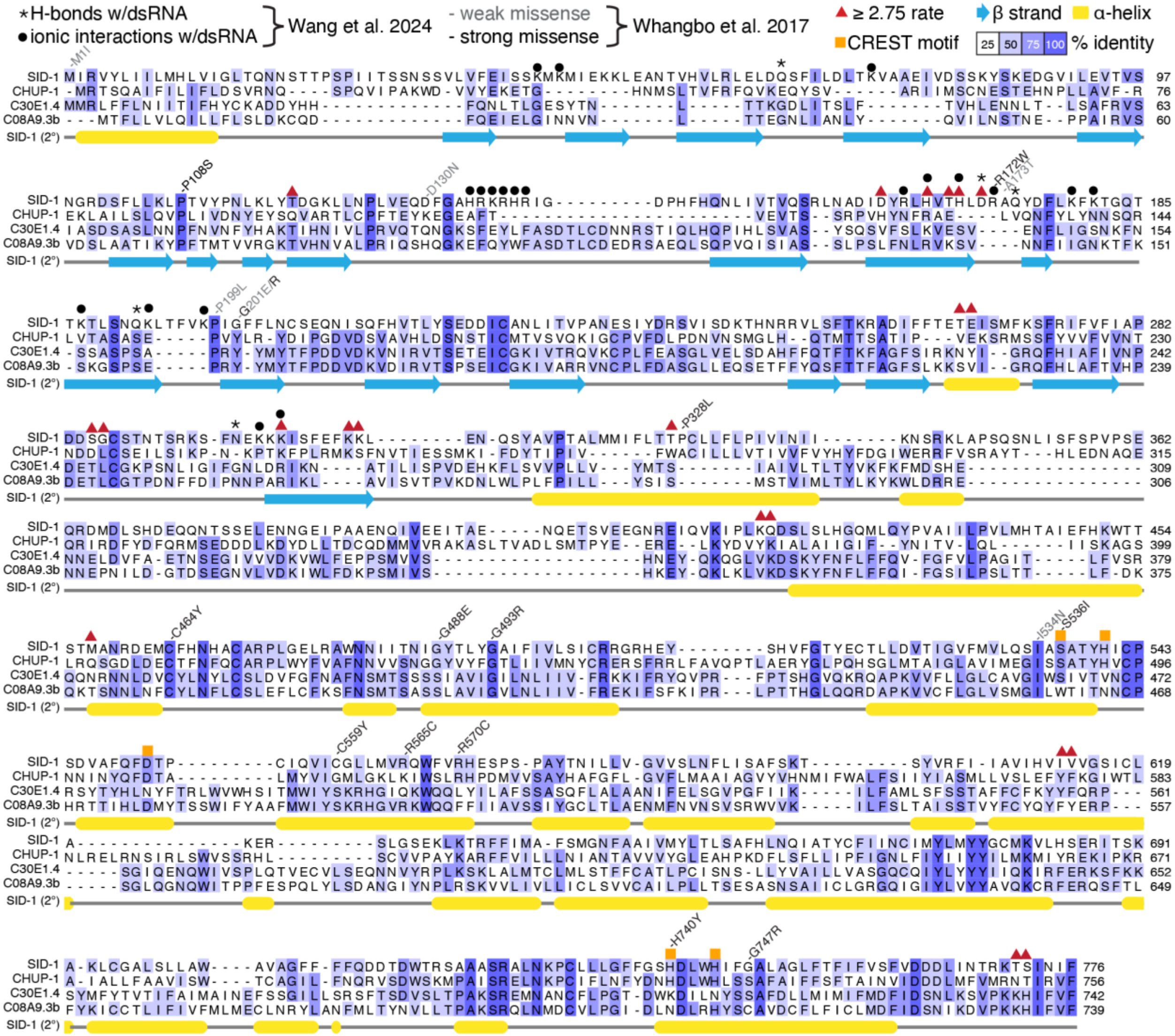


**Figure S6. Multiple sequence alignment of SID-1 and its full-length paralogs**. Protein sequences of SID-1, CHUP-1, C30E1.4, and C08A9.3 (b isoform) were aligned and annotated as in Fig. S3.

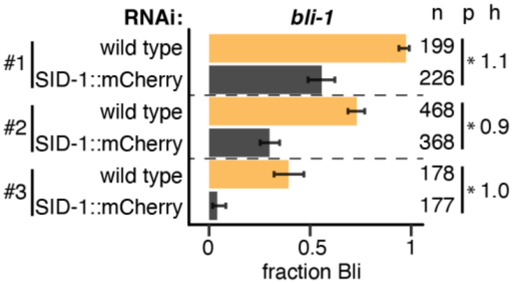


**Figure S7. An RNAi defect in animals with the most functional SID-1::mCherry is detectable when *bli-1* silencing is less penetrant**. Bar plot showing three independent assessments (#1, #2, and #3) of wild type SID-1::mCherry tagged at A399 animals to *bli-1* dsRNA. Asterisks and Cohen’s h are as in Fig. 1C, *middle*. Related to Fig. 5.

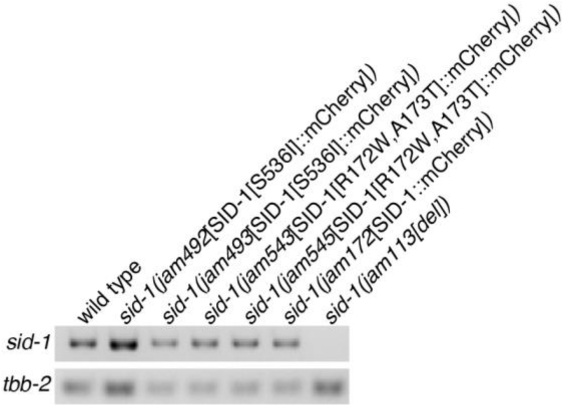


**Figure S8. Animals without detectable SID-1::mCherry fluorescence have detectable *sid-1::mCherryΔpi* mRNA**. Agarose gel comparing mRNA levels measured by reverse transcription of the *sid-1* or *tbb-2* transcripts from wild type and SID-1::mCherry (with mCherry inserted after residue A399) variant animals followed by 30 cycles of PCR. Related to Fig. 7.

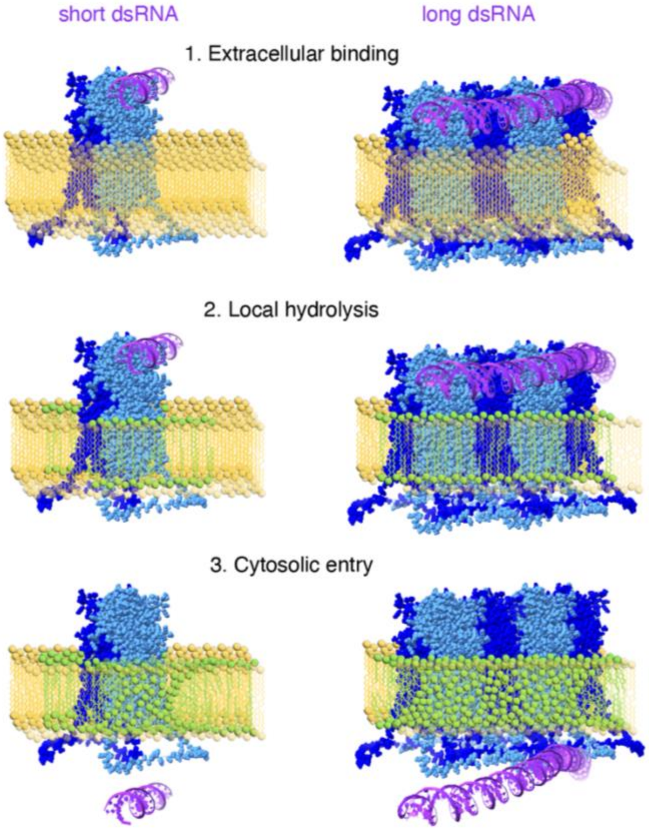


**Fig. S9. A speculative model for comparable uptake of long and short dsRNA.** More SID-1 dimers (blue) bind longer dsRNA (purple), thereby resulting in more local lipid hydrolysis (yellow to green). This proportional disruption of the lipid bilayer by the catalytic activity of SID-1 reduces the barrier for transit to comparable extents for dsRNA of a variety of lengths. SID-1 dimer structure and dsRNA structures separately predicted using the AlphaFold3 server, with lipids drawn in Adobe Illustrator.
